# Flexible computation of reward proximity during foraging competition

**DOI:** 10.64898/2026.12.22.776001

**Authors:** Rin Wang, SeungYub Lee, Junwon Lee, HyungGoo R. Kim

**Affiliations:** Department of Intelligent Precision Healthcare Convergence, Sungkyunkwan University, Suwon 16419, Republic of Korea; Center for Neuroscience Imaging Research, Institute for Basic Science (IBS), Suwon 16419, Republic of Korea; Department of Biomedical Engineering, Sungkyunkwan University, Suwon 16419, Republic of Korea

## Abstract

In nature, animals forage and compete for rewards under uncertainty, where predicting reward proximity helps, especially when opponents dynamically alter reward expectations. Yet the neuronal basis of proximity computations remains elusive. We developed tasks in which mice forage for rewards delivered randomly from one of four ports in a square arena. In mice trained alone (Solo task), ventral striatal dopamine (DA) responses to reward-indicating light cues decreased with distance and angle to the reward, indicating online computation of reward proximity. When two mice competed (Paired task), this spatial dependence weakened on trials in which the opponent was expected to win. Chemogenetic inhibition of the anterior cingulate cortex spared spatial and competitive modulation. Deep reinforcement learning agents trained on both tasks produced temporal-difference errors resembling DA responses. Competition shifted suboptimal behaviors toward goal-directed strategies, as reflected in DA responses. These results reveal flexible and instantaneous computations during dynamic decision-making in natural environments.

## Introduction

Foraging is among the most fundamental problems animals solve. In nature, rewards are scattered unpredictably in space and time, and other animals often compete for them. Under these conditions, the likelihood of obtaining the rewards is not a fixed property but depends on where the animal is, how long it would take to get there, and whether someone else is likely to get there first. Because these factors change from moment to moment, an animal cannot rely solely on past experience; it must estimate, in the moment, the worth of newly arising opportunities. Understanding how the brain makes such state-dependent estimates is therefore central to understanding how adaptive behavior unfolds outside the laboratory.

The neuromodulator dopamine is involved in motivation, learning, and movement (Wise, 2004). Phasic dopamine responses to reward-predicting cues (CueDA) scale with the expected magnitude (Tobler et al., 2005), probability (Fiorillo et al., 2003; Morris et al., 2004), and decreasing delay of reward (Kobayashi & Schultz, 2008; Masset et al., 2025). CueDA is well described as a reward prediction error (RPE) that reports a change in expected value (Schultz et al., 1997; Watabe-Uchida et al., 2017). Much of this understanding, however, comes from paradigms in which the value of a cue (Cohen et al., 2012; Day et al., 2007; H. F. Kim et al., 2015; Matsumoto & Hikosaka, 2009; Schultz et al., 1997; Steinberg et al., 2013), an action, or a location (Farrell et al., 2022; Howe et al., 2013; H. R. Kim et al., 2020) is fixed by design and learned through repeated pairing with outcomes. In such settings, a cue can acquire a stable value over training, and the dopamine response may reflect a value that is recalled rather than computed. Natural foraging poses a different problem: the same cue can signal a large or small expected reward depending on the animal’s situation when the cue appears. Whether, and how, dopamine signals reflect value computed on the fly from the animal’s current state remains largely unknown.

Answering this question also bears on a long-standing gap between spatial and reward processing. Many brain regions represent the animal’s position and its allocentric or egocentric relationship to goals and rewards (Gauthier & Tank, 2018; Hafting et al., 2005; O’Keefe & Dostrovsky, 1971; Ormond & O’Keefe, 2022; Sarel et al., 2017; C. Wang et al., 2018), and the expected delay or effort to obtain a reward is known to discount its value (Day et al., 2010; Kobayashi & Schultz, 2008; Roesch et al., 2007). Yet it is unclear whether such spatial representations are actually used to compute expected value at the moment a decision must be made, or whether the brain falls back on simpler estimates averaged over past experience, which would be cheaper and faster in a rapidly changing environment.

Competition adds a further complication (D. Lee, 2008). When others pursue the same resource, the expected value of an opportunity depends not only on one’s own state but also on the state of the competitor, and an animal that anticipates losing may do better to prepare for another opportunity (Erlich et al., 2025; Lokesh et al., 2022). Repeated losses may also push animals to revise how they pursue rewards altogether. Studies of social competition have largely focused on stable relationships such as social rank and dominance (Li et al., 2022; Padilla-Coreano et al., 2022). By contrast, how the brain evaluates the moment-to-moment advantage of oneself over a competitor, and how such an evaluation could shape reward signals and behavioral strategy, has received little attention.

Acting in a dynamic environment requires transforming spatial representations of both self (Hafting et al., 2005; O’Keefe & Dostrovsky, 1971) and others (Danjo et al., 2018; Omer et al., 2018) into decision variables (Padoa-Schioppa & Assad, 2006; Platt & Glimcher, 1999; Sugrue et al., 2004), but how the brain bridges the two remains poorly understood. One possibility is that the prefrontal cortex combines explicitly represented spatial and social variables; neurons in the anterior cingulate cortex (ACC), for example, encode opponents’ choices and social prediction errors (Haroush & Williams, 2015). Alternatively, decision variables may be learned as a direct mapping from sensory input through trial and error, without explicit intermediate variables. Deep reinforcement learning agents offer a principled way to test the sufficiency of this alternative (Botvinick et al., 2020; Dabney et al., 2020; Mnih et al., 2015; J. X. Wang et al., 2018): they learn to select actions from sensory input by minimizing temporal-difference (TD) errors, a particular form of RPE. Since dopamine is thought to signal moment-by-moment TD errors, we can directly compare dopamine activity with the TD errors of the well-trained agents (R. S. Lee et al., 2024). Here, we explored these possibilities using a novel foraging task in which freely moving mice pursue unpredictable rewards alone or against a competitor, combining dopamine recordings with chemogenetic inhibition of the anterior cingulate cortex and deep reinforcement learning agents trained on the same task.

## Results

### Mice learned to forage random rewards signaled by visual cues

To investigate how mice learn and behave in a reward-predictive environment, we designed a visual cue-based foraging task (Fig. 1A; Supplementary Video 1; see Methods). On each trial, a drop of water (3.75 µL) was delivered through one of four water ports placed on each side of a square arena. A pair of LEDs situated above the water port were activated for 1 second, signaling the delivery of the water reward. Following the delivery of the reward, a randomized inter-trial interval (ITI;10 ± 3s) allowed mice to consume the reward and freely forage for the next one. We first trained mice individually for the random-reward task (“Solo” task). In the early days of training, mice did not learn the contingency between the visual cue and reward, such that mice exhibited long latencies to reach the correct port and frequently licked incorrect ports first (Supplementary Video 1). However, across training days, performance significantly improved as mice began to approach the correct port directly in response to the LED cue (Supplementary Video 2, 3). This improvement on the visually guided goal-directed behavior was quantified by a reduction in the false rate (the proportion of licks at non-rewarded ports before the first lick at the rewarded port; Fig. 1B; r = −0.45, p < 0.0001, Pearson correlation, n = 10–13 mice) and a decrease in latency (time from cue onset to the first correct lick; Fig. 1C; r = −0.73, p < 0.0001, Pearson correlation, n = 10–13 mice). The median latency to reach the rewarded port was consistent across all four ports (Suppl. Fig. S1A).

**Figure 1.**
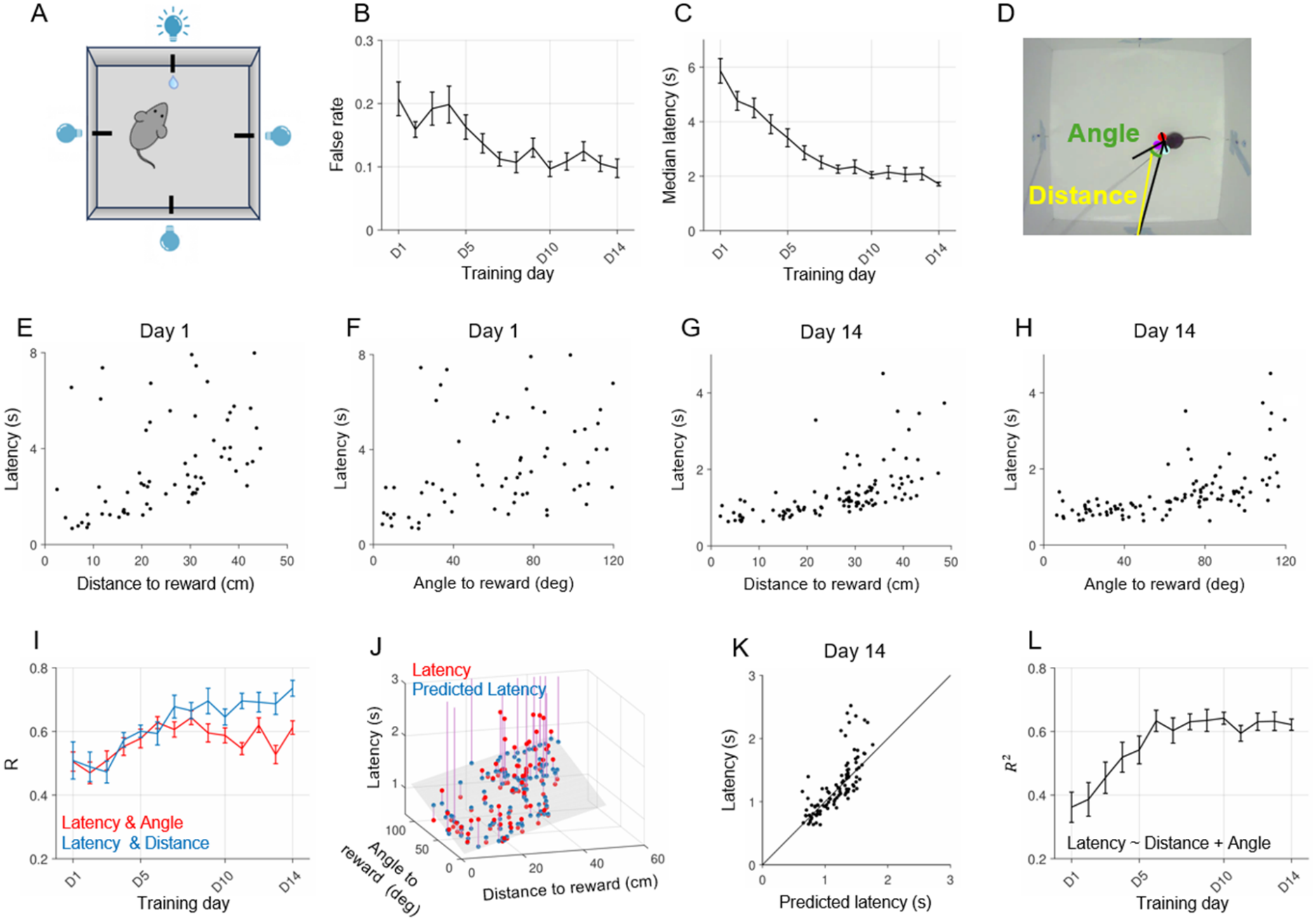
A visually guided random reward foraging task. (A) Schematic of a four-port square arena. (B–C) Changes in false rate (B) and median response latency (C) over training days. (D) Angle (green) and distance (yellow) extracted from an example video frame. (E–H) Trial-by-trial correlations between latency and distance (E, G) or angle (F, H) on Day 1 and Day 14, respectively. (I) Trend of correlation coefficients for distance (blue) and angle (red) across sessions. (J) 3D regression surface. (K) Predicted vs. actual latency on Day 14. (L) Model performance (R^2^) for latency (Latency ∼ Distance + Angle). Some dots with long latencies are missing due to display purpose (E–F: 20/87, G–H: 5/112, J: 11/112, K: 11/112 dots).

### Spatial parameters predict behavioral latency to the reward

To analyze which factors mediate the performance increase in our task, we performed frame-by-frame pose tracking using DeepLabCut (Mathis et al., 2018). Three reference points (nose tip, left/right headplates) were used to calculate the distance and angle relative to the correct port at the cue onset (Fig. 1D). Angle to the target port (θ_target_) was defined as the angular deviation between the line from the headplate center to the nose tip and the direction to the rewarded port (Fig. 1D, green). Distance to the target port (d_target_) was calculated as the Euclidean distance between the nose tip and the rewarded port (converted from pixels to centimeters; Fig. 1D, yellow). Note that mice could only commit to an appetitive approach when visual cues were visible. Since we aim to investigate cue-driven foraging behaviors, to ensure that cues were within the mouse’s visual field, trials where the visual angle (θ_target_) exceeded 120° (Suppl. Fig. S1C, D) were excluded from further analyses.

From the first day of training, we observed significant correlation between latency and distance (Fig. 1E, r_Latency,d_target_ = 0.43, p < 0.0001, Spearman correlation) as well as latency and angle (Fig. 1F, r_Latency,θ_target_ = 0.45, p < 0.0001, Spearman correlation). However, latency is highly variable (SD = 3.81 s), and regression error is large (RMSE = 3.69 s for distance and 3.61 s for angle, respectively), indicating that mice simply happened to find nearby rewards while wandering around lick ports. In contrast, on the last day, the reduced latencies show smaller variability (SD = 1.56 s) and were tightly linearized as a function of both distance (Fig. 1G, r_Latency,d_target_ = 0.65, p < 0.0001, Spearman correlation) and angle (Fig. 1H, r_Latency,θ_target_ = 0.61, p< 0.0001, Spearman correlation) with smaller error (RMSE = 1.54 and 1.48s for distance and angle, respectively). Specifically, the correlation coefficients improved progressively throughout training (Fig. 1I, n = 10–13 mice; red, r = 0.28, p < 0.0005, Pearson correlation between *r_latency,θ_target_* and day; blue, r = 0.53, p < 0.0001, Pearson correlation between r_Latency,d_target_ and day; n = 10–13 mice for 14 days).

We then asked whether these spatial parameters can quantitatively predict the mouse’s trial-to-trial latency. We used a robust multiple linear regression model to generate a predicted latency for each trial.

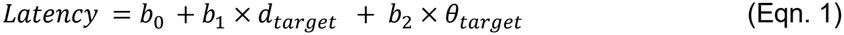

Using a multiple linear regression model, the predicted latency closely matched the latency (Fig. 1J). Consequently, empirical latency was strongly correlated with predicted latency on the last day of training (Fig. 1K; r = 0.78, p < 0.0001, Spearman correlation). Although we eliminated trials with a visual angle exceeding 120 degrees, mice may still have missed the target due to distractions such as grooming. We used robust linear regression models to predict latency in the presence of behavioral outliers. Over the course of training, the coefficient of determination (R²) for each model progressively increased, indicating that latency became more strongly predicted by distance and angle (Fig. 1L, n = 10–13 mice; r = 0.49, p < 0.0001, Pearson correlation, n = 10–13 mice). Examining the time course of the approach revealed that, although both variables decreased concurrently, θ_target_ declined predominantly during the early phase whereas d_target_ decreased mainly during the later phase (Suppl. Fig. S1E; n = 7 mice). These two components of the approach also differed across animals: rotational speed was comparable across mice, whereas approach speed was more variable (Suppl. Fig. S1F).

### Dopaminergic cue response is modulated by momentary spatial parameters

The above analyses show that spatial variables can accurately predict latency. We reasoned that mice may also predict the instantaneous value of the visual cue based on the ongoing spatial information (such as distance and angle) and incorporate that value into the execution of goal-directed behaviors. To examine the neural correlates of the cue-guided behaviors, we expressed GRAB-based dopamine sensors (DA2m or DA3m) in the ventral striatum (Fig. 2A; Suppl. Fig. S3A; see Methods) and monitored dopamine dynamics via fiber photometry (Fig. 2B; Suppl. Fig. S2; see Methods). The cue-evoked dopamine signal (CueDA) was quantified as the average z-scored fluorescence signal within a 0–450 ms window following cue onset (Fig. 2C, yellow horizontal bar). Trials with latencies shorter than 600 ms (Fig. 2C, blue arrow) were excluded. By Day 14, a robust increase in CueDA activity was observed (Fig. 2C, D). Population-level analysis confirmed a gradual increase in the magnitude of CueDA across training days (Fig. 2E; r = 0.58, p < 0.0001, Pearson correlation, n = 10–13 mice). No substantial differences were observed between DA2m and DA3m signals across trials or training days (Suppl. Fig. S3B, C).

**Figure 2.**
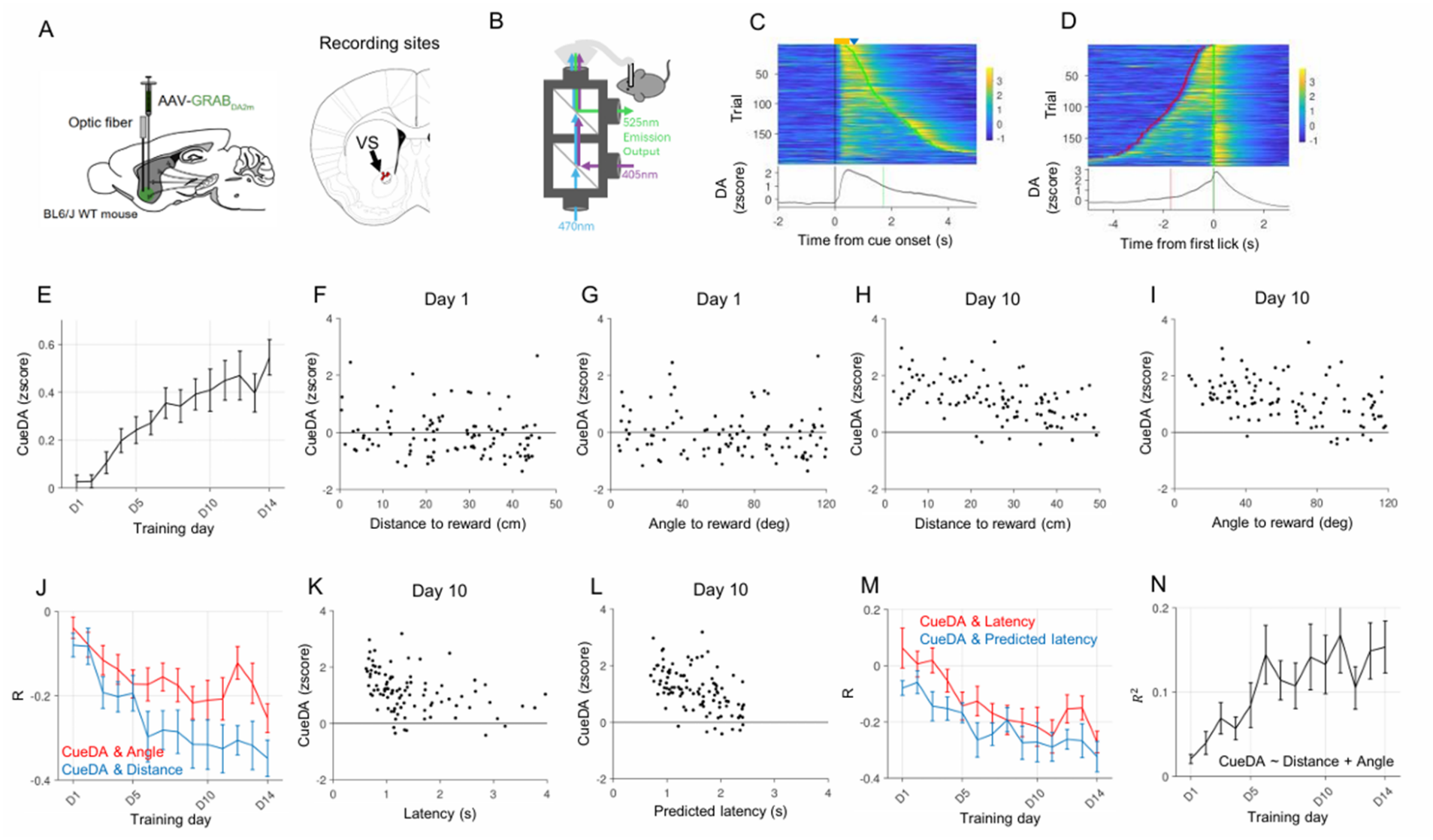
CueDA scales with predicted latency based on spatial variables. (A) Surgical preparation (left) and recording sites (right). (B) Schematic of the fiber photometry system. (C) Dopamine response aligned by cue onset, with trials sorted by latency. Green marks indicate the first lick. The yellow box indicates the window used to quantify CueDA (0–450 ms). The blue arrow marks the 600 ms cutoff; trials with latencies shorter than 600 ms were excluded from analysis. (D) The same dopamine responses as in (C), aligned by the first lick onset. Red marks indicate cue onset. (E) Cue-evoked DA responses (CueDA) across training days. (F, G) CueDA plotted against distance (F) or angle (G) to the reward port on Day 1. (H, I) CueDA plotted against distance (H) or angle (I) to the reward port on Day 10. (J) Correlation coefficients between CueDA and distance (blue) or angle (red) across training days. (K, L) CueDA plotted against latency (K) or predicted latency (L) on Day 10. (M) Correlation coefficients between CueDA and predicted latency (blue) or latency (red) across training days. (N) R^2^ of the regression model across sessions (CueDA ∼ Distance + Angle). Some dots are not shown due to display purpose (K: 3/100 trials).

We further investigated how CueDA is modulated by the animal’s spatial parameters at the time of cue onset. Consistent with behavioral analyses, trials where the angle to the target port exceeded 120° were excluded (Suppl. Fig. S1C, D).

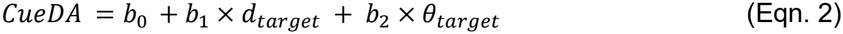

While CueDA showed weak associations with distance (Fig. 2F; r = −0.18, p = 0.07, Spearman correlation) and angle (Fig. 2G; r = −0.15, p = 0.13, Spearman correlation) on the first day of training, respectively, it exhibited significant negative correlations with both distance (Fig. 2H, r_CueDA,d_target_ = −0.55, p < 0.0001, Spearman correlation) and angle (Fig. 2I, r_CueDA,θ_target_ = −0.43, p < 0.0001, Spearman correlation) by Day 10. At the population level, we observed a consistent strengthening of these negative correlations across training sessions (Fig. 2J; red, r_CueDA,θ_target_ = −0.32, p < 0.0001, Pearson correlation between r_CueDA,θ_target_ and day; blue, r_CueDA,d_target_ = −0.44, p < 0.0001; Pearson correlation between r_CueDA,d_target_ and day; n = 10–13 mice for 14 days). As a result, CueDA was negatively correlated with both observed (Fig. 2K; r = −0.45, p < 0.0001, Spearman correlation) and predicted (Fig. 2L; r = −0.56, p < 0.0001, Spearman correlation) latencies. The correlations were gradually developed over training (Fig. 2M; red, r_CueDA,Latency_ = −0.45, p <0.0001, Pearson correlation between r_CueDA,Latency_ and day; blue, r_CueDA,Predicted_latency_ = −0.41, p < 0.0001, Pearson correlation between r_CueDA,Predicted_latency_ and day). Interestingly, CueDA was more strongly correlated with predicted latency than with observed latency across training (p = 0.0017, linear mixed-effects model with a random intercept for each mouse; n = 10–13 mice). Finally, we employed multiple linear regression models incorporating distance and angle to predict CueDA (see Methods). The coefficient of determination (R²) for these models increased significantly over the course of training, indicating that dopamine dynamics became increasingly tuned to the proximity to the reward in an egocentric coordinate system (Fig. 2N; R²: r = 0.38, p < 0.0001, Pearson correlation between R² of the regression and training day, n = 10–13 mice for 14 days). Model comparison further confirmed that combining both distance and angle provided greater explanatory power (*R*^2^) than either parameter alone (Suppl. Fig. S3E). Consistent with the idea that CueDA reflects a genuine prediction, the reward response was significantly larger on trials in which the target port was outside the visual field (θ_target_ > 120°) than on distance-matched trials within it (Suppl. Fig. S3D; p < 0.0001, Wilcoxon signed-rank test), indicating that reward expectation was lower when the cue could not be perceived. Importantly, dopaminergic activity reflected spatial parameters even though the animals did not know *a priori* when and where the visual cue would appear, suggesting that this spatial tuning is a consequence of online computation of egocentric reward proximity.

### Dopamine responses encode instantaneous competitive advantage

We further asked whether and how competing context changes the online computation of proximity and dopaminergic activity. Two mice that had completed the Solo task were placed in the chamber together (“Paired” task; Fig. 3A; Supplementary Video 4; see Methods). The task structure remained identical to the Solo task. Here, the winner of a trial is defined as the mouse that licked the target port first. Overall, the mouse with dopamine recording (hereafter “M1”) and the competitor without neural recording (hereafter “M2”) exhibited comparable winning rates (Fig. 3B, red and blue; Suppl. Fig. S4B for single session example), low miss rates (Fig. 3B, black), and similar median latency across training days (Suppl. Fig. S4C). Furthermore, when mice are categorized by win rate for each session independently, dominant and subordinate mice initially demonstrated greater differences in latencies, but later the differences decreased (Suppl. Fig. S4D). Notably, as training progressed, M1 increasingly gave up—defined as failing to enter the designated ‘give-up check zone’ (Suppl. Fig. S4A)—when M2 reached the port first (Fig. 3C; red; r = 0.27, p = 0.001, Pearson correlation), with M2 displaying analogous behavior when M1 arrived first (Fig. 3C; blue, r = 0.26, p = 0.003, Pearson correlation; Supplementary Video 5). The emergence of giving-up behavior and balanced performance metrics indicates that mice successfully adapted to the competitive environment.

**Figure 3.**
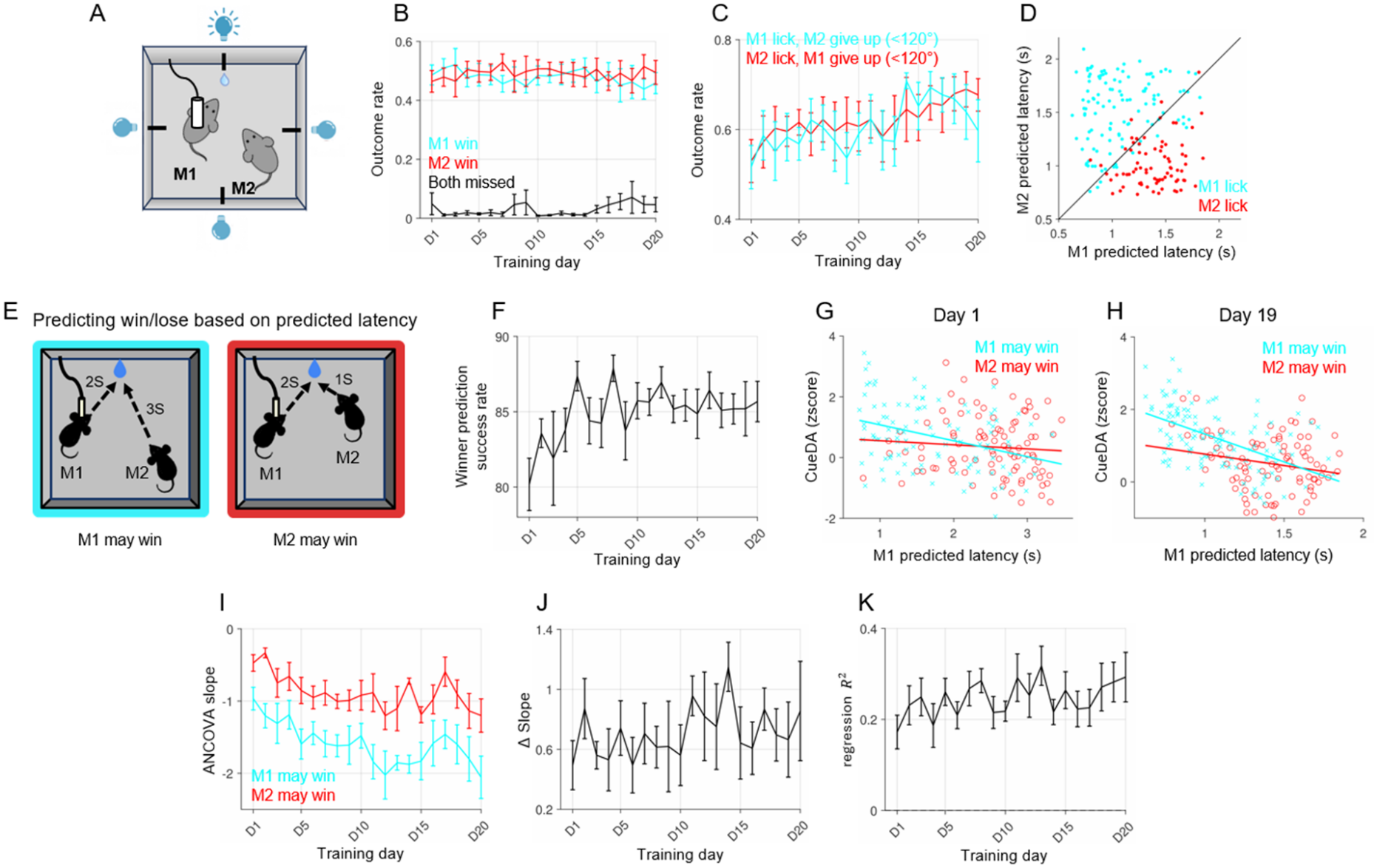
Cue-evoked dopamine signals are modulated by predicted competitive outcomes in the Paired task. (A) Schematic of the Paired task. DA signals were recorded from M1. (B) Competition outcome rates across training days. (C) Give-up rates across training days. (D) Predicted latencies of M2 against that of M1 on Day 19. Each dot represents one trial, colored by the actual winner. (E) Illustration of the win or loss prediction based on predicted latencies. (F) Average success rate of predicting the winner across training days. (G, H) CueDA plotted against predicted latency of M1 on Day 1 (G) and 19 (H). Each dot represents one trial, colored by the predicted winner with shorter latency. (I) ANCOVA slopes over training days. Red, “M2 may win”. Blue, “M1 may win”. (J) ANCOVA Slope difference over training days. (K) Performance (*R*^2^) of the ANCOVA model across training days.

How can we predict the winner on each trial? We first addressed this using the simple model from the Solo task: a regression-based predictive model. First, we modeled M1’s predicted latency at the time of cue onset based on its own spatial variables (distance and angle) via robust linear regression. We then applied M1’s regression coefficients (β_0_–β_2_) to M2’s spatial variables to estimate M2’s predicted latency at the same cue onset (Fig. 3E). For this model, we reasoned that an animal’s predicted latency can only be reliably estimated from trials in which the target lies within its own visual field (*θ*_target_ < 120°). The multiple regression model predicted response latency in the Paired task as accurately as in the Solo task (Suppl. Fig. S4E, F). Based on these predictions, trials were categorized into two groups based on the competitive advantage of M1: “M1 may win” (predicted latency_M1_ < predicted latency_M2_) and “M2 may win” (predicted latency_M2_ < predicted latency_M1_) (Fig. 3E). To validate this approach, we plotted M1’s predicted latency against M2’s predicted latency for each trial. Across trials, actual behavioral outcomes aligned with these predictions: trials in which M1 successfully arrived first (M1 lick) predominantly accumulated in the region where M1 had a shorter predicted latency, whereas M2 wins (M2 lick) clustered in the region corresponding to lower predicted latency for M2 (Fig. 3D; winner prediction success rate: 86.8%). To quantify the performance of this regression-based predictive model, we evaluated how accurately the model could determine the actual winner of each trial. Across training days, the model consistently achieved a high prediction accuracy (averaging above 80% to over 85%), with a significant increase observed over the training, demonstrating that spatial variables reliably account for competitive outcomes in the Paired task (Fig. 3F; r = 0.22, p = 0.01, Pearson correlation).

We hypothesized that the recognition of competitive advantage at the time of cue onset may affect the expectation of reward. For example, at the cue onset, if M1 thinks that M2 is likely to win the trial, M1 may expect less reward. In terms of dopamine cue response, this can be manifested as weakening the negative relationship between predicted latency and CueDA observed in the Solo task (Fig 2L). Note that our task is highly dynamic—the positions of M1 and M2 constantly change, and the cue is activated at random time points and random locations. The random and dynamic nature of the task makes it almost impossible for mice to predict the winner based on outcome history or any perceivable information prior to cue presentation. Therefore, any significant modulation of dopamine activity is likely to result from instantaneous computation right after animal’s perceiving the cue presentation.

As with the Solo task, CueDA in the Paired task was negatively correlated with both distance and the angle to the target port (Suppl. Fig. S4G). A regression model combining distance and angle explained a similar or slightly greater proportion of the variance in CueDA in the Paired task than in the Solo task (Suppl. Fig. S4H) Adding the outcomes of previous trials to this model did not noticeably increase its explanatory power (Suppl. Fig. S4I). Considering the competitive context of the task, we first plotted CueDA against M1’s predicted latency with trials grouped by predicted winner (Fig. 3G). When M1 was likely to win, we observed a significant negative correlation between CueDA and predicted latency, as in the Solo task (Fig. 2L). However, when M2 was likely to win, the slope of this relationship was shallower. In later sessions, CueDA decreased with increasing M1 predicted latency, and this decline appeared steeper in “M1 may win” trials than in “M2 may win” trials, with higher CueDA in “M1 may win” trials mainly at shorter latencies (Fig. 3H). To test whether the slopes differed between the two trial types, we used an analysis of covariance (ANCOVA) with an interaction between trial type and M1 predicted latency:

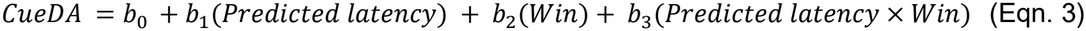

where Predicted latency is the latency predicted for M1 from its own regression model, and Win is 1 for “M1 may win” trials and 0 for “M2 may win” trials. We observed a significant difference in slope (Fig. 3H; slope_M1_may_win_ = −1.53, slope_M2_may_win_ = −0.63; p < 0.0001, ANCOVA). At the population level, the slope for “M1 may win” and “M2 may win” trials became significantly steeper over training days (Fig. 3I; blue, r = −0.33, p = 0.0001; red, r = −0.28, p = 0.0010, Pearson correlation, n = 5–7 mice). Throughout training, however, the slope for “M1 may win” trials was significantly steeper than that for “M2 may win” trials (p < 0.0001, linear mixed-effects model with a random intercept for each mouse; n = 5–7 mice).

Furthermore, tracking the slope continuously from the Solo task into the Paired task revealed that the gradual negative shift established during Solo training bifurcated upon the introduction of a competitor, with “M1 may win” trials exhibiting a markedly steeper negative slope compared to both the Solo baseline and “M2 may win” trials (Suppl. Fig. S4J), although the increase of the slope differences (ΔSlope) was not statistically significant (Fig. 3J; r = 0.11, p = 0.21, Pearson correlation). Note that R² of this ANCOVA model gradually increased throughout training (Fig. 3K; r = 0.17, p = 0.04, Pearson correlation between R² and day). Moreover, during the Paired task, the ANCOVA model explained significantly more variance in CueDA than the regression model based on distance and angle alone (Suppl. Fig. S4H; p < 0.0001, linear mixed-effects model with a random intercept for each mouse; n = 5–7 mice).

We further examined an alternative “competitor-informed” model to test whether M1 takes into account the competitor’s own movement characteristics when predicting the outcome. For that, we performed robust regression using M2’s latency, distance to reward, and angle to reward. M2’s predicted latency was estimated using M2’s regression model. However, we observed neither significant enhancement in ANCOVA slope (Suppl. Fig. S4K, L) nor ANCOVA R^2^ (Suppl. Fig. S4M).

### Chemogenetic inhibition of anterior cingulate cortex reduced CueDA but proximity encoding was not impoverished

Our results from the Solo and Paired tasks suggest that, at the cue onset, the brain flexibly computes 1) predicted latency based on egocentric parameters to the target and 2) competitive advantage, and modulates dopamine activity accordingly. Previous studies have shown that neurons in the prefrontal cortex encode geometrical and competitive variables that can be used to compute these variables (Jeong & Choi, 2025; Murugan et al., 2017). Among prefrontal subregions, the ACC is a candidate for integrating these variables during foraging (Apps et al., 2016; Chang et al., 2013; Kane et al., 2022). However, whether the ACC is causally required for these computations remains unclear, as ACC inactivation in rats slowed responses without changing adherence to the marginal value theorem (Kane et al., 2022). To determine whether the ACC is necessary for the computation of spatial and competitive variables during foraging, we employed a chemogenetic approach (Fig. 4A, B). We expressed an inhibitory designer receptor exclusively activated by designer drug (DREADD) hM4Di in the ACC while simultaneously recording dopamine activity in the VS using DA3m. To induce ACC inactivation, deschloroclozapine (DCZ) was administered intraperitoneally 15 minutes prior to the start of each session (Nagai et al., 2020). Following the acquisition of the Solo task, mice underwent a 4-day testing block with alternating injections (Saline–DCZ–Saline–DCZ). During DCZ sessions, mice exhibited significantly increased latencies compared with saline sessions (Fig. 4C). CueDA responses were significantly attenuated during ACC inhibition (Fig. 4D). Population analysis confirmed a consistent and significant reduction in CueDA magnitude following DCZ administration (Fig. 4E; F_1,30_ = 8.59, p = 0.006, linear mixed-effects model, n = 8 mice). Next, we examined how ACC inhibition affected the dopamine system’s ability to encode the animal’s spatial configuration. In saline sessions, CueDA was robustly predicted by distance and angle. During DCZ sessions, although the *R*^2^ values derived from the multiple linear regression model (CueDA ∼ Distance + Angle) showed a slight downward trend, the reduction did not reach statistical significance (Fig. 4G; F_1,30_ = 0.89, p = 0.35, linear mixed-effects model, n = 8 mice). Similarly, no significant difference was observed in the regression slope between saline and DCZ sessions (Fig. 4F; F_1,30_ = 1.71, p = 0.20, linear mixed-effects model, n = 8 mice). Evaluating individual variations in viral expression levels revealed that higher hM4Di expression tended to be associated with greater DCZ-induced latency prolongation (Suppl. Fig. S5A). Changes in CueDA, regression slope, and explanatory power (R²) showed a similar trend with expression levels, although these relationships did not reach statistical significance (Suppl. Fig. S5B–D).

**Figure 4.**
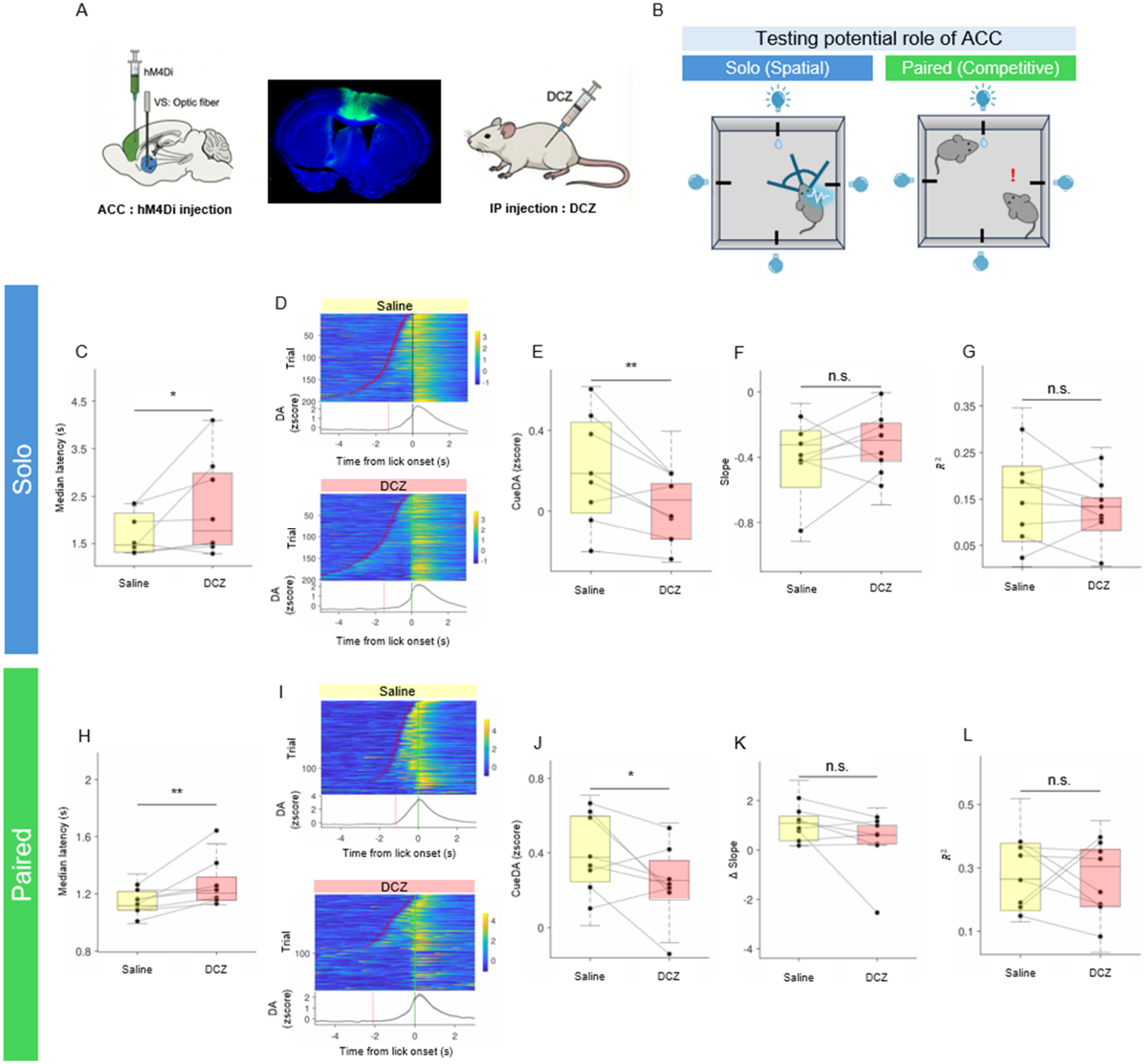
Chemogenetic inhibition of the ACC impairs task performance and attenuates dopamine responses. (A) Left: schematic of viral injection (hM4Di) in ACC and fiber implantation in VS. Middle: representative histological image. Right: chemogenetic inhibition via IP injection of DCZ. (B) Schematic of the Solo and Paired task for testing the potential role of the ACC. (C) Comparison of response latencies between the Saline and DCZ sessions in the Solo task. (D) DA transients aligned to the lick onset for the Saline (top) and DCZ (bottom) sessions. (E) Comparison of CueDA between the Saline and DCZ sessions in the Solo task. (F, G) Comparisons of slope (F) and model R^2^ (G) between the Saline and DCZ sessions. (H) Comparison of response latencies between the Saline and DCZ sessions in the Paired task. (I) DA transients aligned to the lick onset for the Saline (top) and DCZ (bottom) sessions in the Paired task. (J) Comparison of CueDA between the Saline and DCZ sessions in the Paired task. (K, L) Comparisons of Δslope (K) and model R^2^ (L) between the Saline and DCZ sessions in the Paired task. Some dots are missing due to display purpose (I top: 3/205, bottom: 4/163).

To investigate whether the ACC is required for incorporating competitive advantage-related information into dopamine, we inhibited the ACC using DCZ during the Paired task. Consistent with the results in the Solo task (Fig. 4C), we observed a significant increase in median latency between saline and DCZ sessions in the Paired task (Fig. 4H; F_1,30_ = 9.81, p = 0.004, linear mixed-effects model, n = 8 mice). CueDA responses showed a similar pattern: robust responses in saline sessions were attenuated following ACC inhibition (Fig. 4I), and this reduction was significant at the population level (Fig. 4J; F_1,30_ = 5.41, p = 0.03, linear mixed-effects model, n = 8 mice). Furthermore, we examined how ACC inhibition affected the dopamine system using an ANCOVA model. The difference in slopes (ΔSlope) between competitive outcomes and the model’s explanatory power (*R*^2^) showed no statistical differences between saline and DCZ sessions (Fig. 4K, L; ΔSlope: *F*_1,30_ = 2.56, *p* = 0.12; *R*^2^: *F*_1,30_ = 0.07, *p* = 0.79, linear mixed-effects model, n = 8 mice). Unlike the Solo task, viral expression levels in the Paired task showed minimal relationship with DCZ-induced changes in CueDA, latency, slope differences, or model *R*^2^ (Suppl. Fig. S5E-H). Our results suggest that the ACC may not be the dominant source of spatial and competitive parameters responsible for modulating VS dopamine response in our tasks.

### Dopamine signal resembles temporal-difference error in deep reinforcement learning agents based on visual inputs

Our chemogenetic inhibition was based on the idea that spatial and competitive latent variables are encoded in the ACC and might be used to compute predicted latency, as in our regression models (Eqn. 2, 3). Here, we sought evidence for an alternative possibility that the brain may compute action values and prediction errors directly from visual input. In this model-free approach, core latent variables are not necessary. To investigate this, we constructed a virtual arena mimicking our tasks (H: 160 a.u., V: 160 a.u.; see Methods) and trained a reinforcement learning agent based on a double deep Q-network (Fig. 5A; Supplementary Video 6; see Methods). At each timestep, the agent receives visual input. The network comprises convolutional neural network layers followed by a fully connected layer that computes the action value for each of the four actions (stop, go, turn left, and turn right). The agent updates its network weights to minimize the temporal-difference error (see Methods).

**Figure 5.**
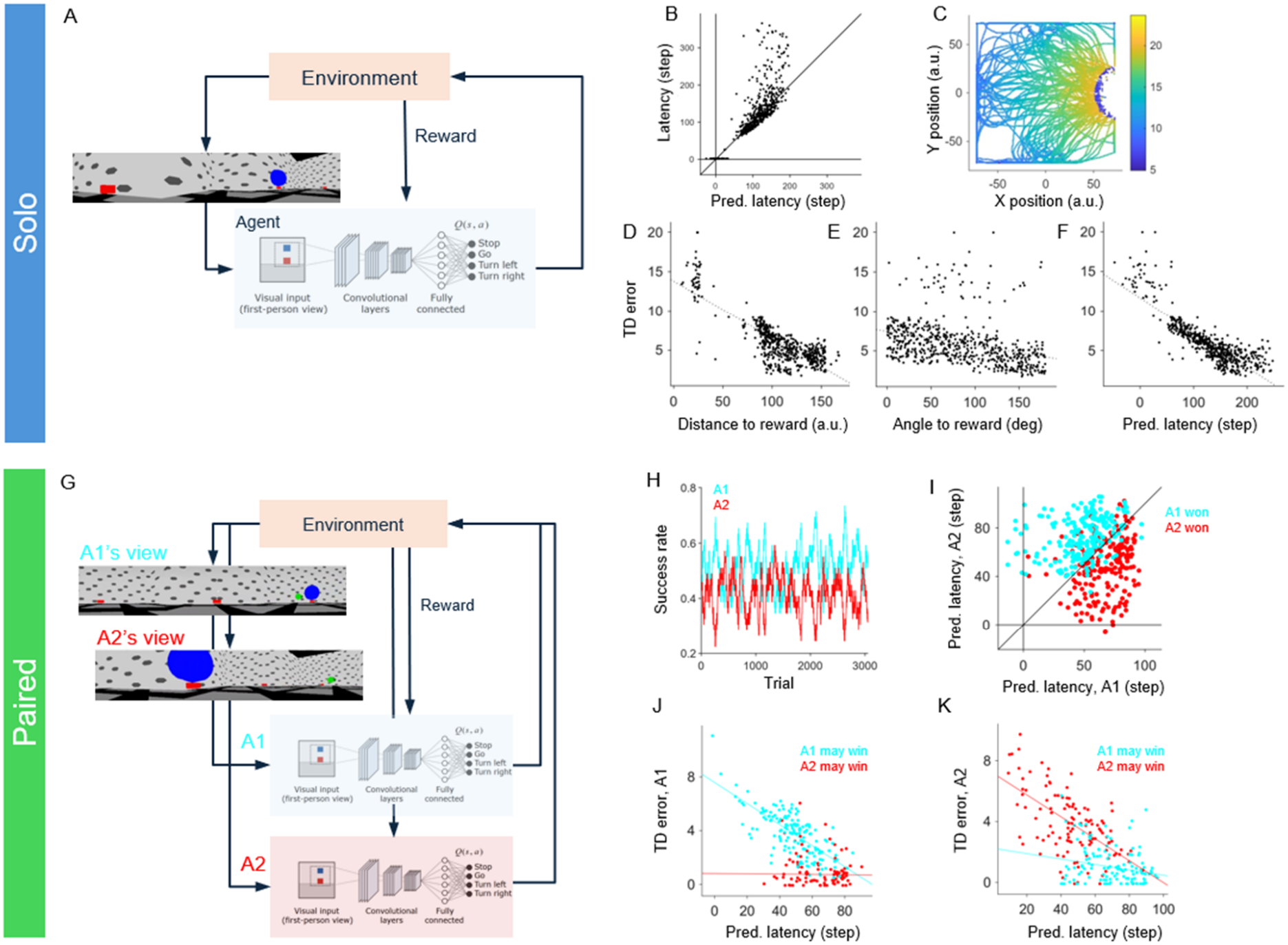
TD error in deep-Q-network agents can explain dopamine activity in both the Solo and Paired tasks. (A) Reinforcement learning framework for the Solo task training. (B) Predicted latency plotted against actual latency. (C) Maximum of action values over position. (D–F) TD error at the cue onset plotted against distance (D), angle (E), and predicted latency (F). (G) Reinforcement learning framework for the Paired task training. Alternating frames were sent to individual agent. (H) Success rates over trials. (I) Predicted latency of A2 plotted against that of A1. Dots represent trials (red: A2 won, blue: A1 won). (J–K) TD error patterns plotted against predicted latency for agent A1 (J) and A2 (K).

The performance of the agent improved gradually over trials (Suppl. Fig. S6), in a progression qualitatively comparable to mouse training. Once the agent established continuous foraging behaviors and goal-directed approaches (Suppl. Fig. S6 right), a robust linear regression model predicted the agent’s latency (Fig. 5B) as shown in mice (Fig. 1K). We further visualized the spatial distribution of expected reward by plotting the maximum action value, 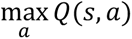, at each position, s, along individual trajectories, overlaid across trials in which reward was delivered at a given port. The maximum action value gradually ramps up with decreasing distance to the target port (Fig. 5C). Importantly, TD error at the time of visual scene onset is inversely correlated with distance (Fig. 5D; r = −0.70, p < 10^-16^, Spearman correlation) and angle (Fig. 5E; r = −0.49, p < 10^-16^, Spearman correlation). TD error shows a strong negative correlation with the predicted latency (Fig. 5F; r = −0.84, p < 10^-16^, Spearman correlation). Our results demonstrated that a deep feedforward network and trial-and-error learning are sufficient to show the dopaminergic pattern we observed in the Solo task.

We further tested the agent’s behavior and TD error in the Paired task. Specifically, we asked whether the agent modulates TD error via the trial-by-trial experience of the visual appearance of the opponent. We extended the reinforcement learning framework in a step-division multiplexed manner, such that two agents alternately take visual inputs and take actions (see Methods). The task is identical, except that the agent now sees the opponent approaching the reward target (Fig. 5G; Supplementary Video 7). Individual agents inherited the same Solo model but underwent independent weight updates based on their own visual inputs and win/lose history. The success rates fluctuate during competition (Fig. 5H). The linear regression model predicted the winner (Fig. 5I, 89%), similarly to the results in mice (Fig. 3D). Remarkably, the slope between TD error at the time of visual scene onset and predicted latency is strongly dependent on the competitive advantage for both agents (Fig. 5J, K), consistent with mice (Fig. 3H). Our results demonstrate that a feedforward deep network without pre-computed latent spatial and competitive variable inputs can show error signals resembling the prediction error signals in biological brains.

### Social competition promotes goal-directed behavior and neural responses

We observed that, during the Solo task, some mice successfully proceeded directly to the correct port (Fig. 6A, left), while others did not follow the visual cue directly but visited incorrect ports along the way (Fig. 6A, right), exhibiting intermittent speed gaps that reflected these unnecessary stops (Suppl. Fig. S7). However, after switching to the Paired task, most mice approached the correct port directly (Fig. 6B). We speculated that increased failures and observation of peers in the competitive environment enhanced learning of more optimal policies and sought for behavioral and neuronal evidence.

**Figure 6.**
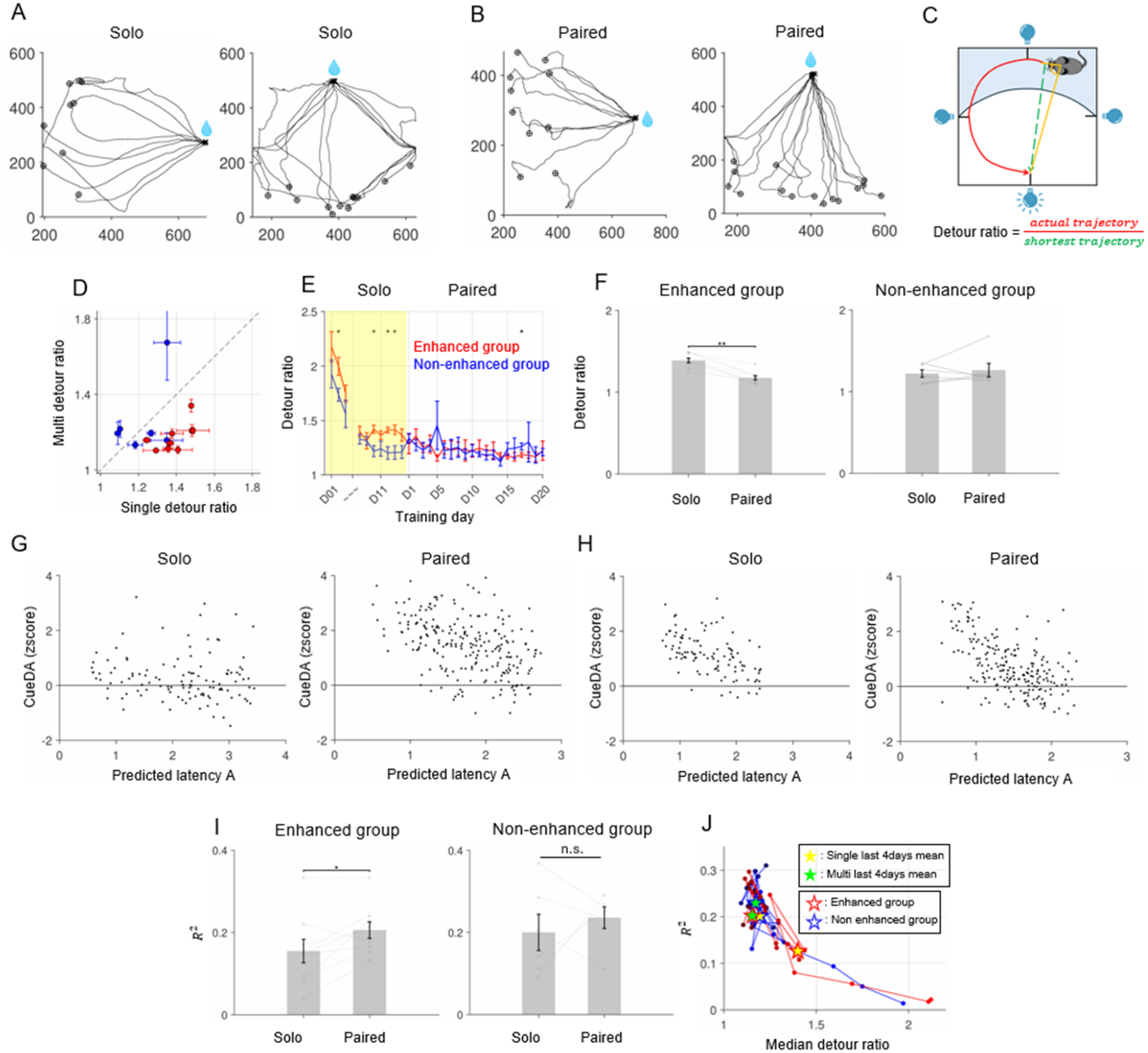
Competition improves path efficiency and strengthens CueDA in a subset of mice. (A) Representative trajectories during the Solo task for a mouse with direct paths (left) and a wandering mouse with inefficient paths (right). (B) Representative trajectories during the Paired task for a mouse with direct paths (left) and a wandering mouse with inefficient paths (right). (C) Schematic of detour ratio calculation (actual trajectory length / shortcut distance). (D) Classification into enhanced (red) and non-enhanced (blue) groups based on detour ratios. (E) Detour ratio across training days. Yellow shading indicates the Solo task period. (F) Comparison of detour ratios between the Solo and Paired tasks for enhanced (left) and non-enhanced (right) groups. (G, H) Scatter plot of CueDA as a function of predicted latency in enhanced group (G) and non-enhanced group (H). (I) Comparison of model performance (*R*^2^, CueDA ∼ Distance + Angle) between the Solo and Paired tasks for enhanced (left) and non-enhanced (right) groups. (J) Median detour ratio and model performance over training days (*R*^2^, CueDA ∼ Distance + Angle). Some dots are missing due to display purpose (G right: 2/234).

To quantify this behavioral change, we defined a metric termed the “detour ratio”, calculated as the actual trajectory distance divided by the shortest distance from the mouse position at the cue onset to the correct port (Fig. 6C red, actual trajectory; green, shortest trajectory). Mice were divided into two groups based on whether their detour ratio significantly improved from the Solo to the Paired task. As training progressed, the “enhanced” group (Fig. 6D; red) showed a progressive decrease in detour ratio during the Paired task, whereas the “non-enhanced” group (Fig. 6D, blue), which had already achieved a low detour ratio by the end of the Solo task, maintained comparable levels in the Paired task (Fig. 6E, yellow box indicates the Solo task period). Consistent with this, the two groups had already differed in detour ratio during the later Solo sessions, indicating that the non-enhanced group had reached a performance ceiling before competition began (Fig. 6E, Wilcoxon rank-sum test, p < 0.05). The enhanced group showed a significantly reduced detour ratio in the Paired task compared to the Solo task (Fig. 6F, left; p = 0.004, Wilcoxon signed-rank test, n = 9 mice), whereas no significant difference was observed between the Solo and Paired tasks in the non-enhanced group (Fig. 6F, right; p = 0.69, Wilcoxon signed-rank test, n = 6 mice). These results suggest that some mice altered their reward-seeking strategy in the presence of a competitor, adopting a more direct and efficient path to the reward.

We reasoned that this behavioral improvement might be accompanied by changes in dopamine activity. To test this, we examined the correlation between CueDA and predicted latency. For the enhanced group, the correlation between CueDA and predicted latency was weak or absent during the Solo task (Fig. 6G left; r = −0.15, p = 0.11, Spearman correlation) but became prominent during the Paired task (Fig. 6G right; r = −0.47, p < 0.0001, Spearman correlation). In contrast, the non-enhanced group exhibited a clear negative correlation between CueDA and predicted latency in the Solo task (Fig. 6H left; r = −0.56, p < 0.0001, Spearman correlation), which was further maintained in the Paired task (Fig. 6H right; r = −0.53, p< 0.0001, Spearman correlation). Across the population, the enhanced group showed a significantly increased R² value in the Paired task relative to the Solo task (Fig. 6I, left; p = 0.03, Wilcoxon signed-rank test, n = 9 mice), whereas the non-enhanced group showed no significant difference (Fig. 6I, right; p = 0.44, Wilcoxon signed-rank test, n = 6 mice). Figure 6J further shows the gradual shift of the regression model performance and median detour ratio over the course of the Solo and Paired task training. Sessions with more efficient trajectories (lower detour ratios) exhibited higher *R*^2^ values, with distinct group-level shifts observed exclusively in the enhanced group between the Solo and Paired conditions (Fig. 6J, red-edged stars). These results suggest that, in a subset of mice, the adoption of a more efficient reward-seeking strategy under competitive pressure is accompanied by improved dopaminergic encoding of predicted latency.

## Discussion

We developed a foraging task whose spatial and probabilistic nature allowed us to investigate how the brain computes reward information in dynamic environments. In the Solo task, we found that dopamine response to the visual cue is inversely correlated with both distance and angle to the reward target. In the Paired task, we revealed that such dopamine responses are further modulated by the relative advantage during competition, suggesting that the brain integrates spatial and social information and can compute reward proximity online. We first hypothesized that the anterior cingulate cortex may encode such spatial and competitive variables and modulate dopamine responses. However, the observed impact of the ACC on spatial and competitive modulation was limited. To probe alternative possibilities, we trained deep learning agents for the competition task. We found that TD error signals in model-free reinforcement learning agents resemble dopamine activity. Finally, we observed that competitive context can change the animals’ task strategy toward cue-directed behaviors and corresponding changes in the dopamine activity.

### Neural substrates of reward processing during naturalistic foraging

Highly controlled experiments—Pavlovian conditioning (Waelti et al., 2001; Steinberg et al., 2013) and head-fixed dynamic foraging tasks (Bari et al., 2019; Sugrue et al., 2004) established that dopamine reports errors in learned value, but in these designs value is attached to a cue or an action by repeated pairing and is therefore available by adaptive update or recall. In natural conditions, the underlying structure of the world is complex and dynamic. It is unclear how the reward processing circuits operate in natural conditions.

Our task contains several key components that can address reward processing in naturalistic foraging. Reward is delivered in one of four random positions. This allows animals to navigate the arena freely while paying attention to the presence of reward. In our task, reward proximity is not a static association but determined dynamically at the time of cue onset. We optimized the size of the arena, such that the latency of reward lies in the order of seconds and competitive advantage varies across trials. This allowed us to examine the effect of spatial and competitive parameters and discounting on the representation of reward.

Our results raise several important questions about brain computations during navigation and natural foraging, such as “how does the brain transform position in space into reward information?” and “how are spatial variables represented in the brain?”. Addressing these questions will require simultaneous recordings in regions that represent allocentric and egocentric space, to test whether and how the spatial variables predicting latency are transformed into reward proximity and affect dopamine activity and behavior.

### Dopamine activity as a temporal derivative of flexible and instantaneous value

Midbrain dopamine activity has been modeled by the reward prediction error hypothesis (Schultz et al., 1997). Specifically, moment-by-moment temporal-difference error successfully explained both phasic and ramping dopamine activities, both in rewarding (H. R. Kim et al., 2020; Farrell et al., 2022) and aversive (Park et al., 2025) situations.

In previous tasks such as the T-maze (Howe et al., 2013) or linear track (H. R. Kim et al., 2020), animals learned a value function as a function of position in the environment, meaning that position is robustly associated with specific levels of reward expectations. In contrast, in the current task, there is no such predefined association between position and reward proximity.

Randomness in the 2D task space makes it virtually impossible to map a position or visual pattern to expected reward before the cue onset. Also, it is unlikely that animals continuously track the expected reward of all four ports and select the relevant one at the LED onset.

Instead, a plausible explanation is that expected reward is computed “on the fly” at the time when animals perceive the LED onset. Specifically, our results in the Solo task clearly demonstrate that dopamine cue response is strongly correlated with spatial parameters. It is unlikely to reflect salience (Kutlu et al., 2021; Matsumoto & Hikosaka, 2009) since the cue response gradually increases over training days (Fig. 2E). Also, in the Paired task, sensory salience would be the same whether the animal may win or not. However, we observed a significant difference in CueDA depending on the predicted outcome (Fig. 3H-J). If CueDA mainly influences motor vigor, it should track observed latency most closely. Instead, CueDA was better explained by latency predicted from distance and angle at cue onset (Fig. 2K, L, M). We further observed significant modulation by predicted outcome (Fig. 3H, I). One plausible explanation is that state value is formed at the time of LED cue presentation (Suppl. Fig. S8B, C), and dopamine activity is the temporal derivative of value function (Schultz et al., 1997; H. R. Kim et al., 2020; Campbell et al., 2025).

How does the brain form a value function that is modulated by estimated latency (Kobayashi & Schultz, 2008; Roesch et al., 2007) on the fly? We consider two possibilities. One is a model-based approach. Animals track allocentric locations in the arena. At the time of cue onset, the brain transforms the allocentric location of the mouse and target to the egocentric distance and angle to the reward target. Then, reward is discounted by the predicted latency or effort. The result of discounting determines the extent of the sudden increase in the value function, manifested as the dopamine cue response. Furthermore, mice may also predict an opponent’s latency (Fig. 3D), and this may also modulate the value function (Suppl. Fig. S8C).

We hypothesized that the ACC encodes the spatial and competitive variables that modulate dopamine, inspired by previous studies (Apps et al., 2016; Chang et al., 2013; Haroush & Williams, 2015; Yoo et al., 2020). Chemogenetic inhibition did not support this hypothesis in its strong form. Inhibition lengthened response latencies in both tasks and reduced the overall magnitude of CueDA, confirming that the manipulation was behaviorally and physiologically effective, yet the dependence of CueDA on spatial and competitive encoding was preserved. One interpretation is that the ACC may scale up the gain of the dopamine cue response, or support the vigor with which animals act on it, rather than supply the spatial computation itself – consistent with the report that ACC inactivation in rats slows response speed without changing adherence to the marginal value theorem (Kane et al., 2022). Another possibility is that the spatial variables may be computed redundantly across multiple brain areas such as the prefrontal cortex, retrosplenial cortex, and hippocampus. In that case, inhibiting any single one of these areas would leave the computation relatively intact. A sharper test would be to inactivate multiple candidate areas and/or directly record spatial variables in the same animals. Alternatively, without predefined spatial and competitive latent variables, the brain may learn value over space, resulting in a decreased output of the value function when an opponent appears in the visual field. We directly tested this possibility using deep reinforcement learning agents (Fig. 5). Our results demonstrate that the TD error signal of the model-free deep Q-network agent closely mimics the spatial relationship observed in the dopamine activity of mice (Fig. 5D-F) and further show competitive modulation in the presence of the opponent (Fig. 5J, K). These results demonstrate that value functions can be sufficiently mapped by trial-and-error processes.

Many studies show that the model-based and model-free systems may work simultaneously (Daw et al., 2011; Collins & Cockburn, 2020) via an arbitration process (S. W. Lee et al., 2014). Although our deep learning network was sufficient to show dopamine activity-like TD errors (Fig. 5D-F, J-K), our results do not rule out the possibility that latent spatial variables are used. The deep network performing spatial foraging can get inputs from neurons encoding spatial variables and responding to sensory features. We believe that navigational foraging tasks combined with computational modeling can provide insights into this possibility. Further study is needed to understand how the brain processes reward and makes decisions during naturalistic foraging.

### Adaptive changes in the neural computations during social competition

While several studies focused on different aspects of competition such as social ranking and dominance (Li et al., 2022; Padilla-Coreano et al., 2022), we did not observe clear evidence of social rank or dominance in the performance (Fig. 3B). We believe this is due to the design of the task: there is no specific reward-rich area, and every reward disappears at a single sip. Therefore, it is not the best strategy to fight against the opponent to take the reward port. It is better to move on and reach the next reward as soon as possible. Consistent with this, animals wandered around the arena constantly rather than contesting the port. Therefore, although social dominance exists, it may not be expressed in our task. Our task could be extended to incorporate more social interaction. By providing a high-reward location (Erlich et al., 2025), we may study how the brain adaptively changes its internal state from “agile seeking” mode to “fighting for food” mode (Padilla-Coreano et al., 2022).

In a subset of mice, competition induced changes in behavioral policy (Fig. 6). We conjecture that the brain may shift from habitual to goal-directed control. What triggered the change in the behavioral policy? One candidate is a much lower success rate in the Paired task. For example, striatal D2 neurons are involved in changes in the choice after failure (Kravitz et al., 2012; Nonomura et al., 2018). It would be interesting to test whether D2 neurons are also involved in such changes in policy. Another factor is observation of the opponent. Observing the opponent could engage mirror neurons (Rizzolatti & Craighero, 2004) or brain areas underlying observational learning (Burke et al., 2010). In our case, it may simply mimic sensorimotor action, or it may trigger a change in the control system itself (Daw et al., 2005; Charpentier et al., 2020).

Correlated neuronal activity was observed during social interactions (Kingsbury et al., 2019; Zhang et al., 2025). In a cooperation task, ablating subnetworks that encode partners impaired cooperation (Jiang et al., 2025). We conjecture that, in our competitive task, correlated neuronal activity between the two animals might underlie the understanding of the opponent’s sensorimotor strategy and drive changes in policy. It may also be used to predict opponent behavior and potentially intentions in more cognitively demanding competition tasks. Additionally, when many opponents compete for limited resources, it may not be feasible to track individual opponents, and the brain may use a different strategy.

Using a semi-naturalistic experimental paradigm, we revealed the instantaneous and flexible computation of reward proximity in the foraging situations via recording of dopaminergic activity. The presence of an opponent affects both online computation and behavioral policy. Our results provide insights into the understanding of adaptive and dynamic decision-making during naturalistic foraging.

## Methods

### Animals

A total of 30 C57BL/6J mice (14 males and 16 females, all aged over 8 weeks) were used in this study. The mice were housed in a controlled environment with a 12-hour light/dark cycle (dark cycle: 07:00–19:00). 13 pairs of 26 mice were co-housed, while the remaining 4 mice (2 pairs) were housed in half cages to prevent aggressive behaviors. All pairs consisted of same-sex animals, and mice that competed in the Paired task were the same pairs that were housed together. Before the start of the experiments, all mice underwent water deprivation for two days. Throughout the experimental period, water was provided as a reward during tasks, with supplemental water provided as needed to maintain health and ensure that body weight was maintained at approximately 80% of their initial free-feeding weight. All procedures were conducted in accordance with Sungkyunkwan University Institutional Animal Care and Use Committee (SKKU IACUC) regulations and approved by the committee.

### Surgery and viral vector injection

All surgical procedures were performed under anesthesia. Mice were initially anesthetized with 4% isoflurane and maintained at 0.5–1.0% with an oxygen flow rate of 0.5–1.0 L/min. To ensure stable anesthesia, a mixture of ketamine (100 mg/kg) and xylazine (10 mg/kg) was administered via intraperitoneal (i.p.) injection prior to securing the mice in a stereotaxic frame (Narishige SR-AR). Body temperature was maintained at 37°C using a heating pad, and ophthalmic ointment was applied to prevent corneal desiccation. The scalp was disinfected with povidone, and 0.05 mL of lidocaine was injected subcutaneously for local analgesia. After making an incision to expose the skull, a craniotomy was performed at the target coordinates using a dental drill.

#### Surgery for monitoring dopamine activity

AAV-hSyn DA2m (Sun et al., 2020) or AAV-hSyn DA3m (Zhuo et al., 2024) was injected into the targeted brain regions (n = 6 for DA2m, n = 15 for DA3m). Because both sensors yielded consistent and comparable z-scored dopamine transients and developmental trajectories across the whole experiments (Suppl. Fig. S3C), data from both cohorts were pooled. A volume of 300–400 nL was delivered using a glass micropipette at a rate of 0.01 µL/min to minimize tissue damage. The micropipette was left in place for 10 minutes before being slowly withdrawn to prevent backflow. The virus was targeted to the ventral striatum (AP: 1.1 mm, ML: 1.0 mm, DV: −4.1 mm). Following the injection, a head plate was affixed to the skull with dental cement. A mono fiber-optic cannula (200 μm diameter, Doric Lenses) was implanted into the ventral striatum (length: 5 mm; DV: −4.1 mm or −4.05 mm relative to brain surface). The implants were secured with additional dental cement. Postoperatively, mice were kept on a heating pad until they recovered from anesthesia and were allowed a two-week recovery period with *ad libitum* access to food and water before behavioral training.

#### Surgery for chemogenetic inhibition

In a subset of mice (n = 8), for chemogenetic inhibition of the ACC, AAV-hSyn-hM4D(Gi)-EGFP was bilaterally injected into four sites at the following coordinates: AP: +0.3 mm, ML: ±0.3 mm, DV: −1.4 mm; and AP: +1.4 mm, ML: ±0.3 mm, DV: −1.7 mm. A volume of 300 nL was delivered to each site. Following the virus injection, the procedures for dopamine sensor expression and head-plate attachment were performed as described above.

### Experimental setup

The experimental chamber measured (width: 45 cm, length: 45 cm, height: 35 cm) and was equipped with LED indicators and corresponding water ports, each positioned at the center of the four walls (Fig. 1; Supplementary Videos 1–5). The LEDs were positioned 6.5cm and 12.5 cm above the floor, while the water ports were located 3 cm from the floor. The blue LEDs were controlled using a custom-made MATLAB-based software. Water delivery was managed via four solenoid valves (LHDA1233115H, The Lee Company) that were driven by transistors (BS170). Arduino Uno microcontroller generated a 30 ms pulse independently for each reward valve. Licking behavior was detected using capacitive touch sensors (AT42QT1070, Adafruit), which generated a 5V TTL signal upon the mouse’s contact with the port. The LED onsets and the lick signals for each reward port were sampled at 1kHz and stored using a data acquisition board (PCIe-6321, National Instruments). Mice movements and social interactions were captured at 60Hz using a top-down camera mounted 60cm above the bottom of the chamber. An infrared LED facing the camera was installed for video synchronization.

### Experimental paradigms

We designed a reward foraging task in which a water reward was delivered at one of four water ports (hereafter, ‘target port’) in a randomly interleaved manner (R. Wang et al., 2024; Supplementary video 1; See also Erlich et al., 2025). To signal reward delivery, the two LEDs above the target port blinked for one second, and the corresponding solenoid valve delivered approximately 3.75uL of water. Target ports were randomized to ensure that the location of the subsequent reward remained unpredictable. Each trial was separated by an inter-trial interval (ITI), which was uniformly randomized between 7 and 13 s (mean = 10s). The experiment consisted of two sequential behavioral paradigms: the Solo task followed by the Paired task.

#### Solo task

During the Solo task, a mouse performed the task alone in the chamber. The duration of this task varied by individual performance, averaging 18 days (ranging from 8 to 23 days). The criterion for completing the Solo task was established based on two pieces of evidence: the saturation of false rate and median latency as a behavioral indicator, and the emergence of a robust cue-evoked dopamine response (CueDA). Specifically, each animal graduated from the training once its dopamine transient in response to the reward-predicting cue reached a plateau. Consequently, for the early-trained mice that completed the task within 8 days, their data were not included in the population analysis of subsequent training days (e.g., days 9–15), as they had already advanced to the Paired task. Mice performed 201.4 ± 13.2 trials for 58.0 ± 4.5 mins.

#### Paired task

In this task, both mice were placed in the same behavioral chamber simultaneously, performing the same foraging protocol as in the Solo task. The Paired task was conducted over a period of 20 to 29 days. Mice performed 316.8 ± 57.1 trials for about 94.7 ± 20.9 mins. We ran more trials to compensate for the low success rate caused by competition with the other mouse in the Paired task.

### Chemogenetic inhibition experiments

To investigate the effect of chemogenetic ACC inhibition on reward proximity computation and dopamine responses, a separate cohort of mice (n = 8 mice) was administered Deschloroclozapine (DCZ, Hello Bio, UK). DCZ powder was dissolved directly in sterile saline to a stock concentration of 0.1 mg/mL. Following the completion of the Solo task training, we conducted a 4-day testing block with alternating saline and DCZ injections (Saline–DCZ–Saline–DCZ). In all injections, either saline or DCZ (1 mg/kg, administered at a volume of 0.2 mL per 20 g body weight) was administered intraperitoneally 15 minutes prior to the start of the behavioral session. This interval was strictly maintained to allow any acute motor effects to subside before data collection. Mice stayed in the home cage to allow the animals to settle down from any potential change of internal state following injection. Upon completion of the four sessions of chemogenetic experiments, these mice transitioned to the Paired task training. Once the task performance was stabilized, the same 4-day injection protocol (Saline–DCZ–Saline–DCZ) was repeated.

### Summary of animals used in the experiments

A table showing protocol, animal IDs, and figure numbers

| Protocol and analysis | Animal | Figure |
|---|---|---|
| Solo task | 1–14* (batch 1)<br>1-7: M1<br>8-14: M2 | Figure 1<br>Supp. Figure 1<br>Figure 2<br>Supp. Figure 2<br>Supp. Figure 3 |
| Paired task | 1–14* (batch 1)<br>1-7: M1<br>8-14: M2 | Figure 3<br>Supp. Figure 4 |
| DCZ Solo task | 15–30 (batch 2)<br>15-22: M1<br>23-30: M2** | Figure 4<br>Supp. Figure 5 |
| DCZ Paired task | 15–30 (batch 2)<br>15-22: M1<br>23-30: M2 | Figure 4<br>Supp. Figure 5 |
| Solo and Paired task (effect of competition) | 1–7 from batch 1<br>15-22 from batch 2 | Figure 6<br>Supp. Figure 7 |

\*In batch 1, VS recording was not conducted from one animal (m14) but used for Paired task (paired with m7). We excluded m14 from behavioral analyses.
\*\*In batch 2, VS recording was not conducted from M2 (animals 23-30). We used M1 for neural and behavioral analyses.

### Fiber photometry

Fiber photometry was used to monitor dopamine (DA) activity in freely behaving mice during behavioral tasks (Fig. 2A, B). To achieve high-fidelity recording under naturalistic conditions, a dual-wavelength excitation strategy was implemented to correct for motion-induced artifacts. The system consisted of two kinematic multimode fiber optic cubes (FOFD3-A, Thorlabs), a GFP emission filter (MF525-39, Thorlabs), a dichroic filter (MD416, Thorlabs), and a photoreceiver (Model 2151, Newport). Excitation light was delivered via two fiber-coupled LEDs: a 470 nm LED (M470F4, Thorlabs) for DA-dependent fluorescence and a 405 nm LED (M405FP1, Thorlabs) to capture motion component.

Excitation lights were delivered through a patch cord (400 µm core diameter, Doric lenses), and the resulting fluorescence (centered around 525 nm) was collected via the same optical path in the opposite direction. The signal was reflected by a dichroic mirror, filtered, and converted to voltage signal by the photoreceiver (Model 2151, Newport). To isolate the signals evoked by the two wavelengths, we utilized a time-division multiplexing (TDM) approach (Fig. S2A; Akam & Walton, 2019). The 470 nm and 405 nm LEDs were alternately pulsed (1 ms ON, 4 ms OFF) using an Arduino Uno. This TDM scheme ensured independent sampling of fluorescence from each excitation source while minimizing spectral crosstalk. This setup successfully replicated the principles of dual-wavelength systems like pyPhotometry. The photoreceiver output, LED control pulse, and synchronization pulse were digitized at 4 kHz using a data acquisition board (NI USB-6001, National Instruments) and stored using a custom-written MATLAB software. The synchronization pulse was generated by DAQ (PCIe-6321, National Instruments) in the main experimental setup.

Dopamine signals were recorded via fiber photometry during both the Solo and Paired tasks. For the Paired task, only one of the two mouse’s (M1) activity was monitored.

### Histology

After the completion of behavioral and neural data collection, histological analysis was performed to verify the locations of the fiber cannula tips and viral expression. Mice were deeply anesthetized and transcardially perfused with phosphate-buffered saline (PBS), followed by 4% paraformaldehyde (PFA) in PBS. The brains were extracted, post-fixed in 4% PFA for 24 hours at 4°C, and subsequently dehydrated in a 30% sucrose solution for 48 hours for cryoprotection. Coronal sections (100 µm thickness) were obtained using a cryostat. The sections were mounted and stained with 4’,6-diamidino-2-phenylindole (DAPI; Vectashield) to visualize cell nuclei. Only animals with confirmed targeting to the ventral striatum were included in the final analysis.

### Behavioral and neural data preprocessing

#### Video data preprocessing

To enable precise tracking of animals, two colored markers were placed on each mouse’s left and right headplate. In the Paired task, M1 was identified by red and blue markers while M2 was identified by orange and green. DeepLabCut (Mathis et al., 2018) was employed to track the nose tip, left headplate, and right headplate for each animal. We trained the pose estimation neural network model to recognize color markers and extracted positions for each mouse independently. An external infrared LED was used to signal the start and end of each trial, whose brightness was used to align video frames with trial events. To ensure tracking accuracy and verify the absence of tracking artifacts, we examined the distribution of frame-to-frame displacement, confirming that movement distances remained within realistic physiological limits (Suppl. Fig. S1B)

#### Spatial parameter extraction and behavioral data preprocessing

Three body features from the above video preprocessing (x- and y-coordinates x 3 body parts = 6 channels) were synchronized with the behavior data using trial onset timestamps and then upsampled at 1kHz to match the sampling rate with other behavioral data. The results were then loaded for each mouse for the Paired task.

Based on the estimated poses, we extracted the following spatial parameters (Fig. 1D):

● Distance to reward (d_target_): The Euclidean distance (cm) between the mouse’s nose tip and the rewarded port in each video frame.
● Angle to reward (θ_target_): The angular deviation between the mouse’s head direction and the rewarded port. We first computed heading vector v_head_ and target vector v_target_ based on the x and y pixel coordinates of nose, head, and water port. We applied the arctangent to the difference of their slopes (m_head_ and m_target_)

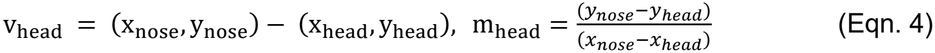

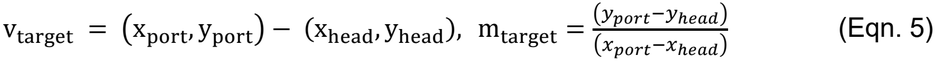

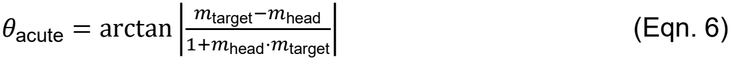

Because this formula treats the vectors as undirected lines, it yields only acute angles (0°–90°). We therefore used the line connecting the two head-plate markers as a reference to resolve the remaining ambiguity: when the nose tip and the port lay on the same side of this line (i.e., the port was in front of the mouse), θ_target_ = θ_acute_; when they lay on the opposite sides, θ_target_ = 180° –θ_acute_. The resulting angle was unsigned, ranging from 0° to 180°, with smaller values indicating that the port was positioned closer to the direction of the nose tip.

For the Paired task, it is important to identify which mouse licked the port first to determine the winner of individual trials. For each lick onset, we determined the licking mouse based on which animal’s nose tip was closer to the port.

#### Photometry data preprocessing

Photometry signals were acquired using alternating 470 nm and 405 nm LED illumination, with each delivered as a 1 ms pulse followed by a 4 ms interval (Suppl. Fig. S2A top; 5 ms cycle). To ensure sufficient temporal resolution for both the 1 ms LED pulse and the fluorescence emission time course, the sampling rate was set to 4 kHz. First, pulse onsets for 470nm and 405nm LED were extracted. The fluorescence intensity was quantified by averaging voltage signal using a 3.7 ms time window aligned by 470 nm and 405 nm pulse onset, respectively. The two signals were upsampled to 1 kHz via linear interpolation (Suppl. Fig. S2A middle). The 470 nm signal (Suppl. Fig. S2A bottom, blue) was regressed on 405 nm signal (Fig. S2A bottom, red). The best-fit signal (Suppl. Fig. S2A bottom, yellow) was subtracted from the 470 nm signal to obtain the residual motion-corrected signal (Suppl. Fig. S2A bottom, purple).

Since the motion-corrected signal is still in the photometry DAQ time, we synchronized the signal to the main experimental setup. The onsets of sync pulse were extracted on both photometry DAQ and main setup DAQ. Using linear regression, photometry DAQ timestamps were converted to the main experimental setup DAQ timestamps. The signal was then interpolated to match 1ms timestamps of the main setup DAQ (Suppl. Fig. S2B top). To deal with slow signal drift, baseline correction was implemented by subtracting the 10th percentile of the signal within a moving 2-minute window (Suppl. Fig. S2B top, red). Finally, drift-corrected traces (Suppl. Fig. S2B middle) were z-scored using the mean and standard deviation of the entire session to normalize across sessions and animals (Suppl. Fig. S2B bottom).

### Deep learning agent simulations

We trained deep learning agents using reinforcement learning framework and examined if the dopamine activity we observed can be explained.

#### Reinforcement learning (RL) framework

We used a reinforcement learning framework to communicate between Python deep learning agents and a MATLAB-based rendering and experimental control engine. In our laboratory, we used Virtual Reality MATLAB Engine (VirMEn; Aronov & Tank, 2014) to generate the virtual environment and render the first-person view images. To mimic the wide visual field of mice, we rendered three adjacent views (left, front, and right), each covering 90° horizontally, for a total of 270°. The agent’s visual field therefore extended 135° to each side of the heading direction, slightly wider than the 120° per side used in our analysis of the mice. The RL framework transfers the images to a python-based deep learning agent through memory-mapped files. The python agent’s chosen action is marked on different memory-mapped files, which in turn is read by MATLAB and the camera position of VirMEn engine is updated based on the new position. The synchronization of communication between MATLAB and Python is achieved by repeated monitoring of separate memory-mapped flag files. In the Paired environment, VirMEn engine alternately communicated with the two agents in a frame-by-frame manner (e.g., odd frames are for agent 1, and even frames are for agent 2). Before rendering the frame for the corresponding agent, the camera was positioned to the agent’s position and the virtual objects representing the opponent were placed at the opponent’s position.

#### Environment and agent

We designed a virtual square arena (160 a.u.) and implemented tasks in the virtual environment. Similar to the Solo task, a blue LED object (Fig. 5A, blue object) signals the delivery of reward on a trial. A reward (+20) is given to an agent if the agent approached within 30 a.u. to the water port (Fig. 5A, red object). The episode terminates either at the reward delivery or trial timeout. The visual scene was turned off during the inter-trial interval. The agent can perform four actions: stop, go forward, turn left, and turn right. ‘Go forward’ action advanced the agent by 1 a.u. per frame. The ‘Turn left’ and ‘Turn right’ actions kept the same displacement magnitude while rotating the agent 5.7 deg counterclockwise or clockwise, respectively. To promote exploration, a small negative reward was given for the ‘stop’ action (−0.05). Following the animal training procedures, we first trained agents on a Solo task then on the Paired task. Each agent used double deep Q-network (DDQN) architecture (Hasselt et al., 2016; Mnih et al., 2015) to compute action value (Q-value) for each discrete action, and choose the action with the highest action value. During training, the proportion of random action was determined by epsilon parameter (see below). Temporal-difference errors were computed at the output nodes and were propagated backward to update weights of the network. The virtual tasks differed slightly from the mouse tasks: 1) the LED stayed on until the end of the trial, and 2) the visual scene was turned off during the inter-trial interval. The first feature allowed us to use a simple feedforward network without memory, and the second produced a clear TD error at cue onset.

#### Solo task training

The agent underwent three phases of training. First, in the “Solo, fixed start” phase, on each trial, it was placed at the center with a fixed orientation (0 deg) in the arena (100,000 steps), Next, in the “Solo, random start” phase, the agent started at one of nine locations (−10:10:10 a.u. for both dimensions) and 12 orientations (0:30:330 deg, 100,000 steps). In the last “Solo, continuous start” phase, the position and orientation of the agent were not reset but continued across trials (100,000 steps), mimicking the animal’s motion in the experiments.

#### Paired task training

The agent further continued training in the Paired tasks. Here, the agent was able to see an opponent (Fig. 5G). The weights of the two agents were inherited from the same Solo agent training, but underwent independent learning based on their own visual inputs and rewards (“Paired, phase 1”, 300,000 steps). Rarely, defeated trials introduced suboptimal biases in action choice. In that case, we further trained the agents (“Paired, phase 2”, 300,000 steps). Since both frames and actions are multiplexed, individual agents move slower. To avoid failures due to timeout, agent’s speed in the Paired task was doubled (2 a.u.).

#### Visualization

We plotted max(Q(s, a)) as a function of position (Fig. 5C) and TD error as a function of spatial variables (Fig. 5D, E). TD error was computed as follows:

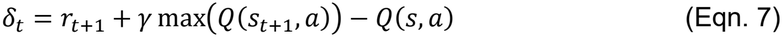

For the Paired task analyses, we used the last 500 trials of training in which the angle from the agent’s heading direction to the rewarded port was less than 120° for A1 (Fig. 5J) or A2 (Fig. 5K).

#### Hyperparameters

We used the following hyperparameters to train the double deep Q-network. Most of the parameters are fixed, and we varied learning rate and epsilon across training phases.

Common hyperparameters:

| **Variable Name** | **Description** | **Value** |
|---|---|---|
| buffer_size | Replay buffer capacity (number of transitions stored) | 10000 |
| learning_starts | Random-action warmup steps before gradient updates begin | 0 |
| batch_size | Minibatch size sampled from the replay buffer per gradient update | 32 |
| tau | Target network Polyak averaging coefficient (1.0 = hard copy) | 1.0 |
| gamma | Discount factor for future rewards | 0.993 |
| train_freq | Environment steps between gradient updates | 4 |
| gradient_steps | Gradient updates performed at each training interval | 1 |
| target_update_interval | Steps between target network syncs (hard update, since tau=1.0) | 1000 |
| max_grad_norm | Maximum gradient norm for gradient clipping | 10 |

Parameters varied across learning phases:

| **Variable Name** | **Description** | **Solo, fixed start** | **Solo, random start** | **Solo, cont. start** | **Paired, Phase 1** | **Paired, Phase 2** |
|---|---|---|---|---|---|---|
| learning_rate | Adam optimizer learning rate | 5e−5 | 5e−5 | 5e−5 | 3e−5 | 2e−5 |
| exploration_initial_eps | Starting epsilon (random-action probability) for this phase | 1.0 | 0.2 | 0.5 | 0.3 | 0.2 |
| exploration_final_eps | Epsilon value after annealing completes | 0.1 | 0.1 | 0.1 | 0.05 | 0.1 |
| exploration_fraction | Fraction of training over which epsilon decays initial→final | 0.3 | 0.6 | 0.8 | 0.8 | 1.0 |

### Quantification and Statistical analysis

#### Visualization of time course data

We used MATLAB libkm toolbox (https://github.com/HRKimLab/libkm) for plotting individual and average time courses of lick, speed, and photometry data. The lick timestamps were aligned to cue onset and converted to lick rate using a sliding window (100 ms). The results were averaged across trials for individual animals. For single-session plots, shadings indicate s.e.m. across trials. For population-level analysis, these average traces from individual animals were further averaged across subjects within each condition. For population plots, shadings indicate s.e.m. of the means. Continuous data such as speed and photometry followed same routine except for that no smoothing was applied.

#### Statistical tests

Statistical tests are indicated in the text or figure legends. Associations were assessed using Pearson or Spearman correlations, and paired comparisons using Wilcoxon signed-rank tests. Effects of chemogenetic inhibition were tested using linear mixed-effects models, and differences in regression slopes using ANCOVA. one-, two-, and three-star marks on the plot denote p value < 0.05, 0.01, 0.001, respectively. Shadings and error bars represent s.e.m.

#### Behavioral data analysis

The latency was defined as the time from cue onset to the first lick at the correct reward port. To ensure that recorded behaviors were cue-driven, trials with latencies shorter than 600 ms were excluded because these likely resulted from accidental water delivery while animals were randomly approaching or licking the rewarded port. Additionally, trials where the mouse’s orientation relative to the reward port exceeded 120° at cue onset were excluded as cue might not be visually perceivable to the animal. These criteria were applied consistently to both behavioral and neural analyses.

We hypothesized that latency reflects task proficiency and is modulated by spatial variables. To test the influence of distance and angle on response timing, we calculated Spearman’s rank correlation and employed both simple and multiple linear regression models. To limit the influence of behavioral outliers, models predicting latency were fitted using robust linear regression (MATLAB fitlm with the RobustOpts option). Multiple linear regression is as follows:

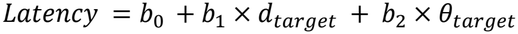

#### Neural data analysis

To quantify cue-evoked dopamine responses (CueDA), we calculated the mean z-scored fluorescence within a 0 – 450 ms window following cue onset. Using regression framework as the behavioral analysis, we evaluated how spatial parameters influence dopamine dynamics:

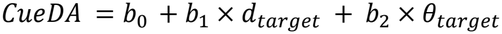

Note that we employed standard linear regression rather than robust regression for the neural data analysis; although neural signals generally exhibit higher noise levels, outliers were not skewed and did not distort the regression fits as severely as they did for the behavioral latency analysis.

To investigate the relationship between dopamine signaling and competitive behavior, we implemented a regression-based predictive model. First, we estimated “M1’s predicted latency” using its own spatial variables at cue onset via robust linear regression. The resulting coefficients (B0-B2) were then applied to the competitor’s (M2) spatial variables at the cue onset to estimate “M2’s predicted latency” (Fig. 3D). A separate “competitor-informed” model was also trained using M2’s own regression coefficients for comparison (Suppl. Fig. S4K–M).

To assess whether dopamine activity reflects a competitive advantage, we performed an Analysis of Covariance (ANCOVA). Trials were categorized by the predicted winner (M1 latency is shorter vs. M2 latency is shorter). We compared CueDA across these groups while using M1’s predicted latency as a covariate to control for the absolute timing of the response. ANCOVA (Eqn. 3) was fitted separately for each mouse and session; therefore, no random effect of mouse was included in this model.

## Acknowledgements

We thank Hoyeon Jang, Yeowon Kim, Hyein Kim, Jongheon Kim for developing an early version of the MATLAB-Python deep learning framework and generic analysis functions to diagnose agent training. We thank Jongwon Yun for helping with the DLC analysis. We thank Mijoo Park for providing the population analysis function. This work was supported by National Research Foundation (NRF) of Korea (Nos. 1711198566, 2710081229, and 2710089502), and the Institute of Information & communications Technology Planning & Evaluation (IITP) grant funded by the Korea government (MSIT) (No. RS-2026-25507282).

## Author contributions

R.W. and H.R.K. conceived the experiments. R.W. and S. L. performed animal surgery. R.W. conducted experiments. R.W. and S.L. analyzed the data. J. L. and H.R.K. performed agent training. H.R.K. supervised the project. R.W. wrote the first draft. All authors modified and commented on the manuscript.

### Competing interests

The authors declare no competing interests.

### Data and code availability

The code written for this study and data will be publicly shared upon peer-review publication.

---

**Supplementary Figure 1.**
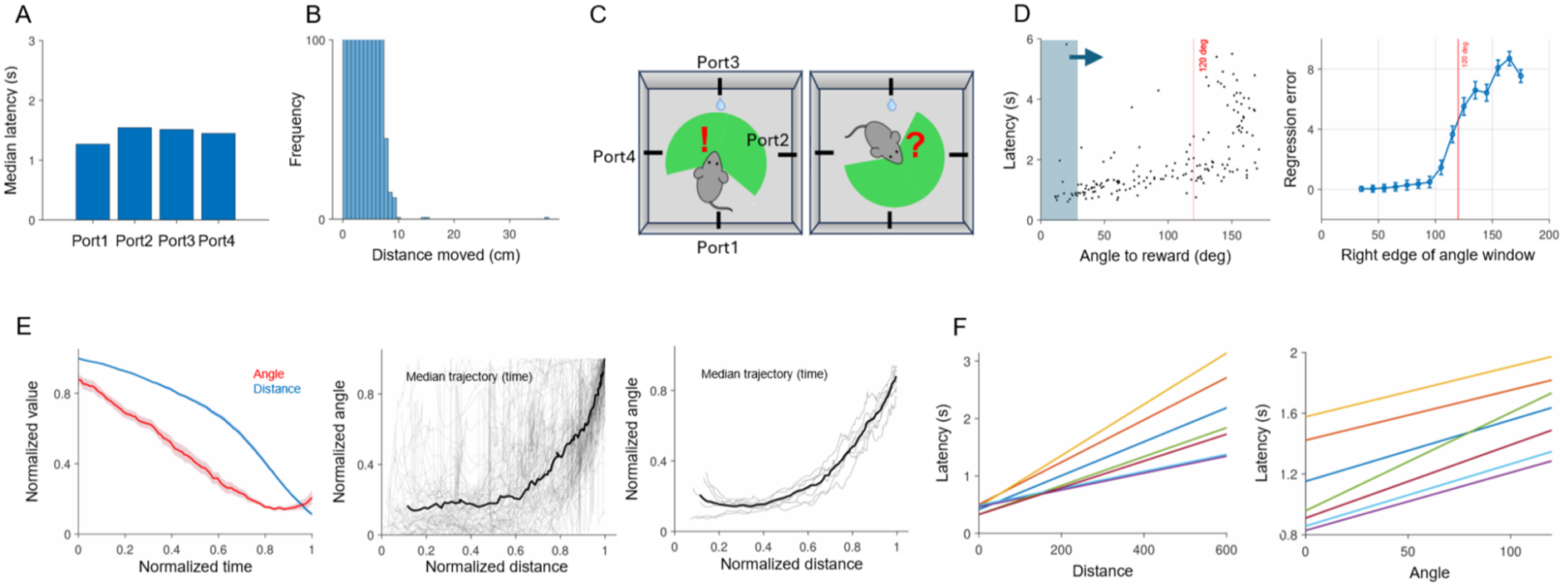
Behavioral validation of the task and derivation of the visual-field criterion. (A) Median latency across reward ports. (B) Distribution of movement distances per trial for outlier detection. (C) Schematic of the reward port within the mouse visual field. (D) Left: latency as a function of the angle to the reward port. Right: regression error as a function of the right edge of a 30 deg sliding angle window (blue shading). (E) Normalized angle and distance to the target port from cue onset to 300 ms before the first lick, shown over normalized time (left; red, angle; blue, distance; n = 7 mice) and as angle–distance trajectories for individual trials in an example session (middle; gray, trials; black, median) and for individual mice (right; gray, mice; black, mean). (F) Regression slopes (beta values) for distance (with angle fixed at 0°, left) and angle (with distance fixed at 22.5 cm, right) predicting latency on Day 14. Some dots are missing due to display purpose (D: 13/179).

**Supplementary Figure 2.**
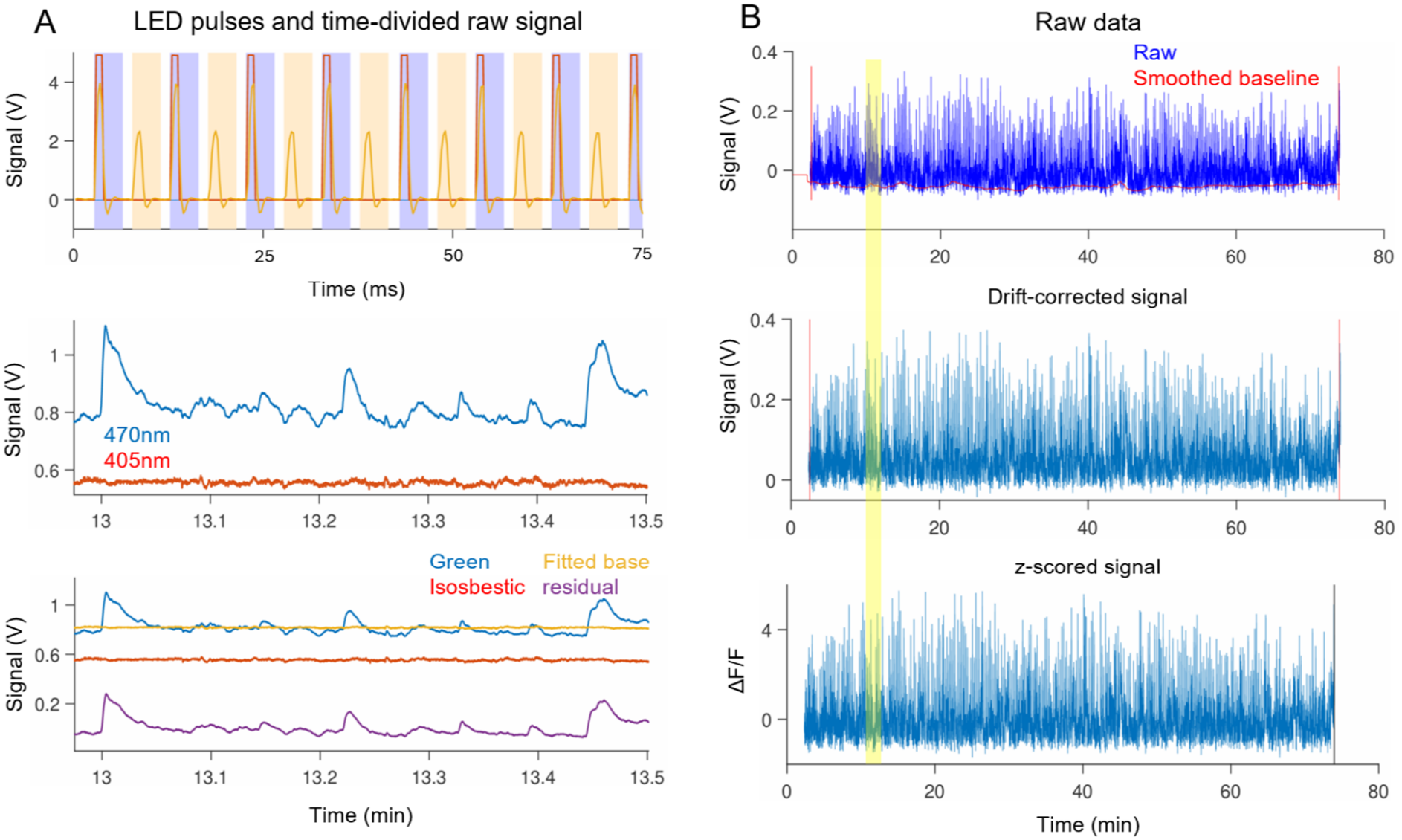
Preprocessing of the photometry data. (A) Top: raw voltage data from photoreceiver showing the time-division multiplexing using 470 nm and 405 nm excitation LEDs. Blue and orange shadings show the temporal windows for quantifying the individual light intensities. Middle: Emission signals from 470nm (blue) and 405nm (orange) are quantified separately using individual windows. Bottom: 470nm signal was regressed on 405nm signal (yellow), and the residual signal (purple) is used for further analysis. (B) Top: a baseline (red) was estimated from the residual signal (A, purple). Middle: The base was subtracted to obtain a drift-corrected signal. Bottom: z-scored DA trace was computed using a global mean and std.

**Supplementary Figure 3.**
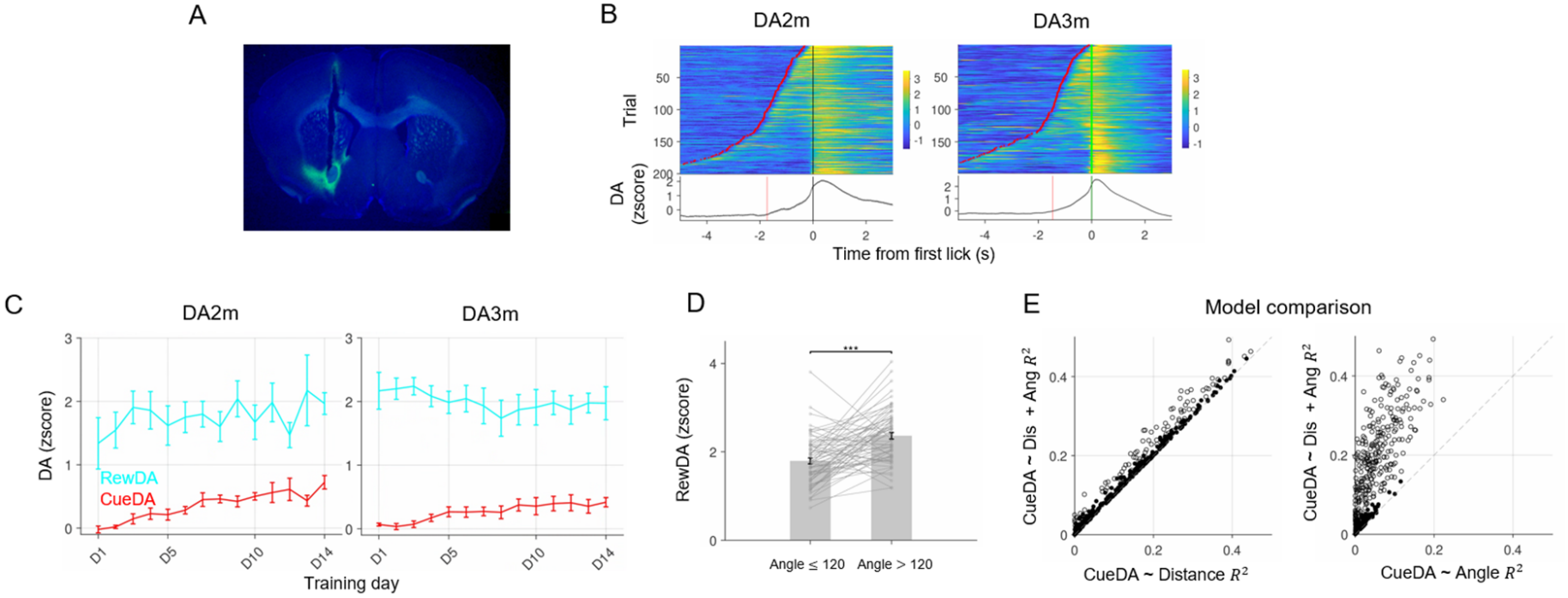
Histology, dopamine sensor comparison, and regression model comparison for CueDA. (A) An example histology image. (B) Z-scored dopamine signals aligned by the first lick using DA2m (left) and DA3m (right) dopamine sensors. (C) Cue-evoked (red) and reward-evoked (blue) dopamine responses in mice expressing DA2m (left; n=6, batch1) and DA3m (right, n=7, batch1) sensors. (D) Reward-evoked dopamine responses (RewDA) on trials in which the target port was within (angle ≤ 120°) or outside (angle > 120°) the visual field at cue onset. (E) Comparison of model performance (R²) for CueDA. The R² of the two-variable model is plotted against single-variable models.

**Supplementary Figure 4.**
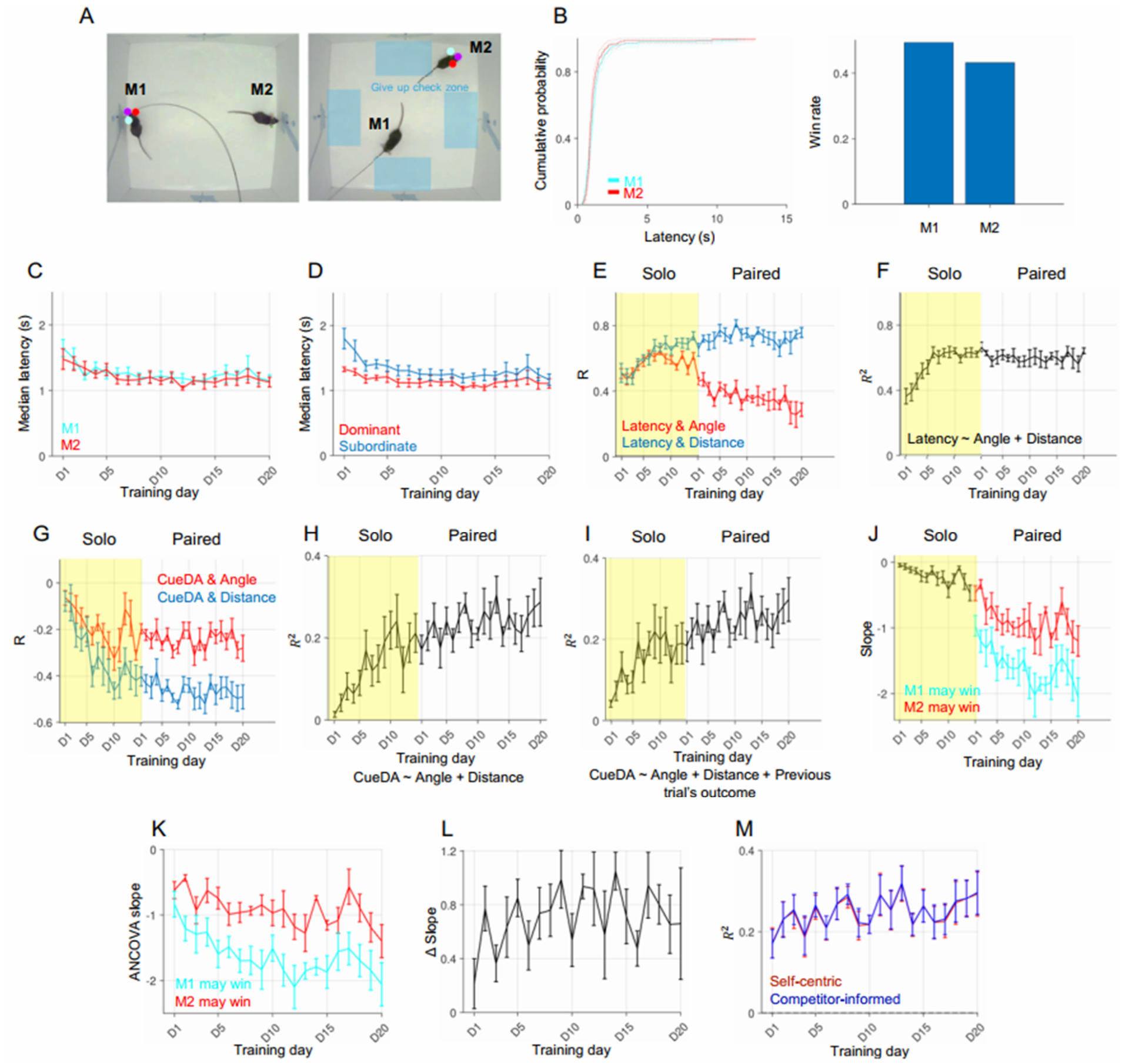
Behavioral characterizations and comparisons of alternative models in the Paired task. (A) An example image of tracking M1 using DeepLabCut (left). Give-up check zone is indicated in blue shadings (right). (B) Cumulative probability of response latencies (left) showing the fraction of trials completed within a given time. Win rates for M1 and M2 (right). (C) Median latencies for M1 and M2 across training days. (D) Median latencies for dominant and subordinate mice individually identified for each session. (E) Correlation coefficients of latency with angle (red) and distance (blue). The yellow box indicates the Solo task period, while the white background indicates the Paired task period. (F) Explained variance (*R*^2^) of the behavioral model (Latency ∼ Angle + Distance). (G) Correlation of CueDA with angle (red) or distance (blue). (H) Model performance (*R*^2^) for predicting CueDA using spatial parameters (CueDA ∼ Angle + Distance). (I) Model performance (*R*^2^) for predicting CueDA using trial history (CueDA ∼ Angle + Distance + Previous trial’s outcome). (J) Slopes of predicted latency and CueDA relationship during the Solo task (black line) and Paired task for “M1 may win” (blue) and “M2 may win” (red) trials. (K–M) Results using the competitor-informed model. (K) Slopes of CueDA vs. M1 predicted latency. Format as in Fig. 3I. (L) Difference in DA response slopes over training days. Format as in Fig. 3J. (M) Comparison of (*R*^2^) between the original (red) and competitor-informed (blue) models.

**Supplementary Figure 5.**
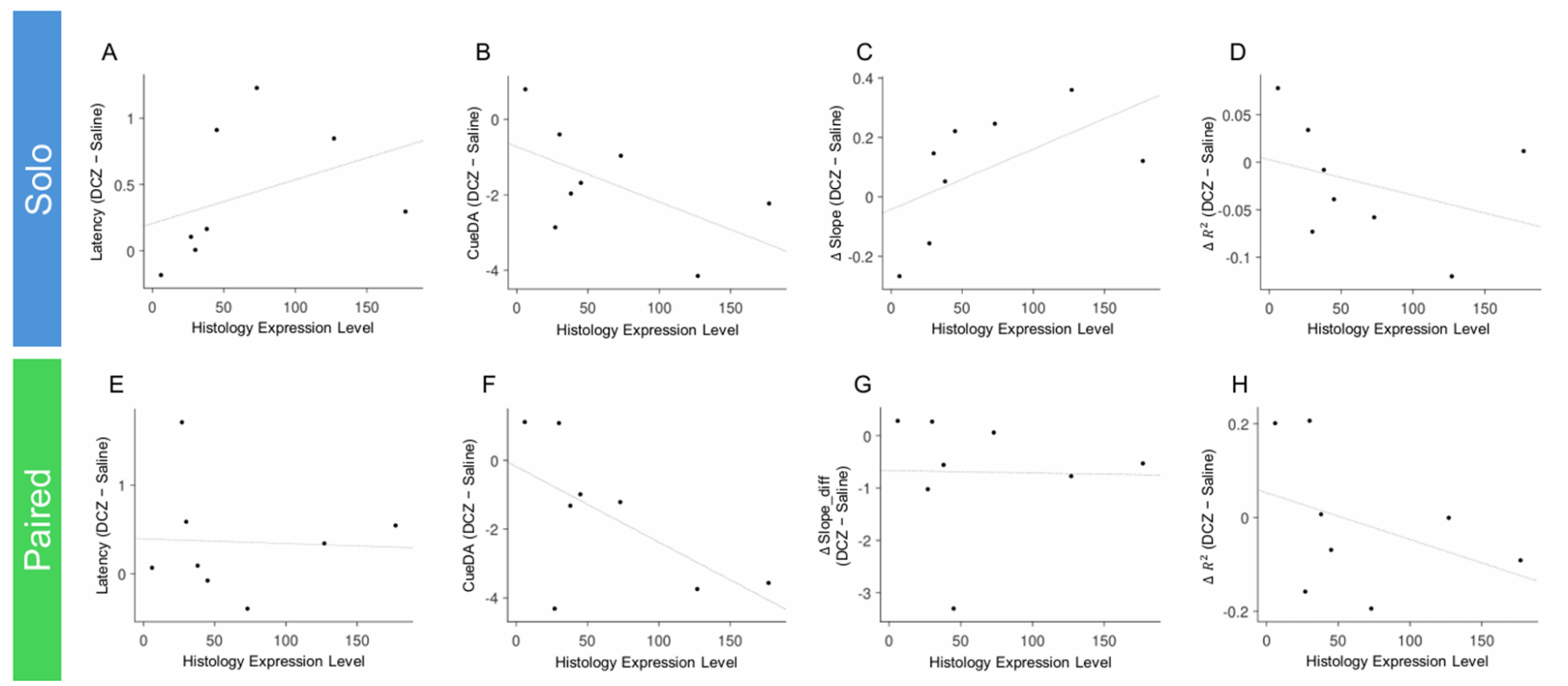
Chemogenetic effects and viral expression levels. (A–D) Effects of chemogenetic inhibition as a function of expression level in the Solo task. A: Latency change (DCZ − Saline). B: CueDA response change (DCZ − Saline). C: Slope change in CueDA vs. predicted latency plot (ΔSlope, DCZ − Saline). D: Model performance (CueDA ∼ Angle + Distance) change (Δ *R*^2^, DCZ − Saline). (E–H) Effects of chemogenetic inhibition as a function of expression level in the Paired task. E: Latency change (DCZ − Saline). F: CueDA response change (DCZ − Saline). G: change in the slope difference between “M1 may win” trials and “M2 may win” trials (Δ slope diff, DCZ –Saline). H: Model performance (CueDA ∼ Angle + Distance) change (Δ *R*^2^, DCZ − Saline).

**Supplementary Figure 6.**
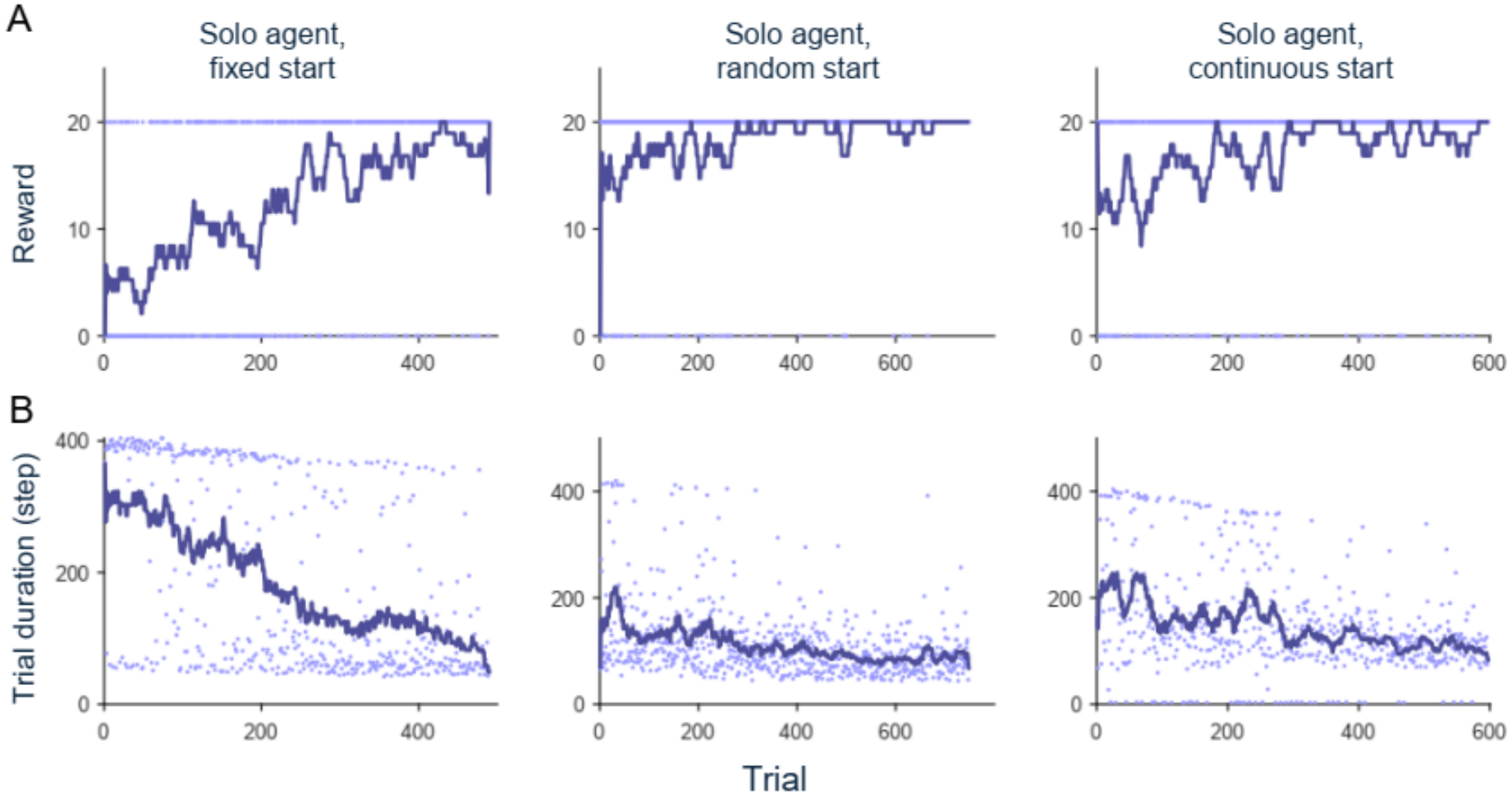
Agent training results. (A) Obtained reward value (light purple) and moving average (dark purple, 20-point average) plotted against trials as an agent underwent initial fixed start training (left), random start (middle), and continuous start (right). (B) Trial duration (light purple) and moving average (dark purple, 20-point average) plotted against trials. Training data same as in (A).

**Supplementary Figure 7.**
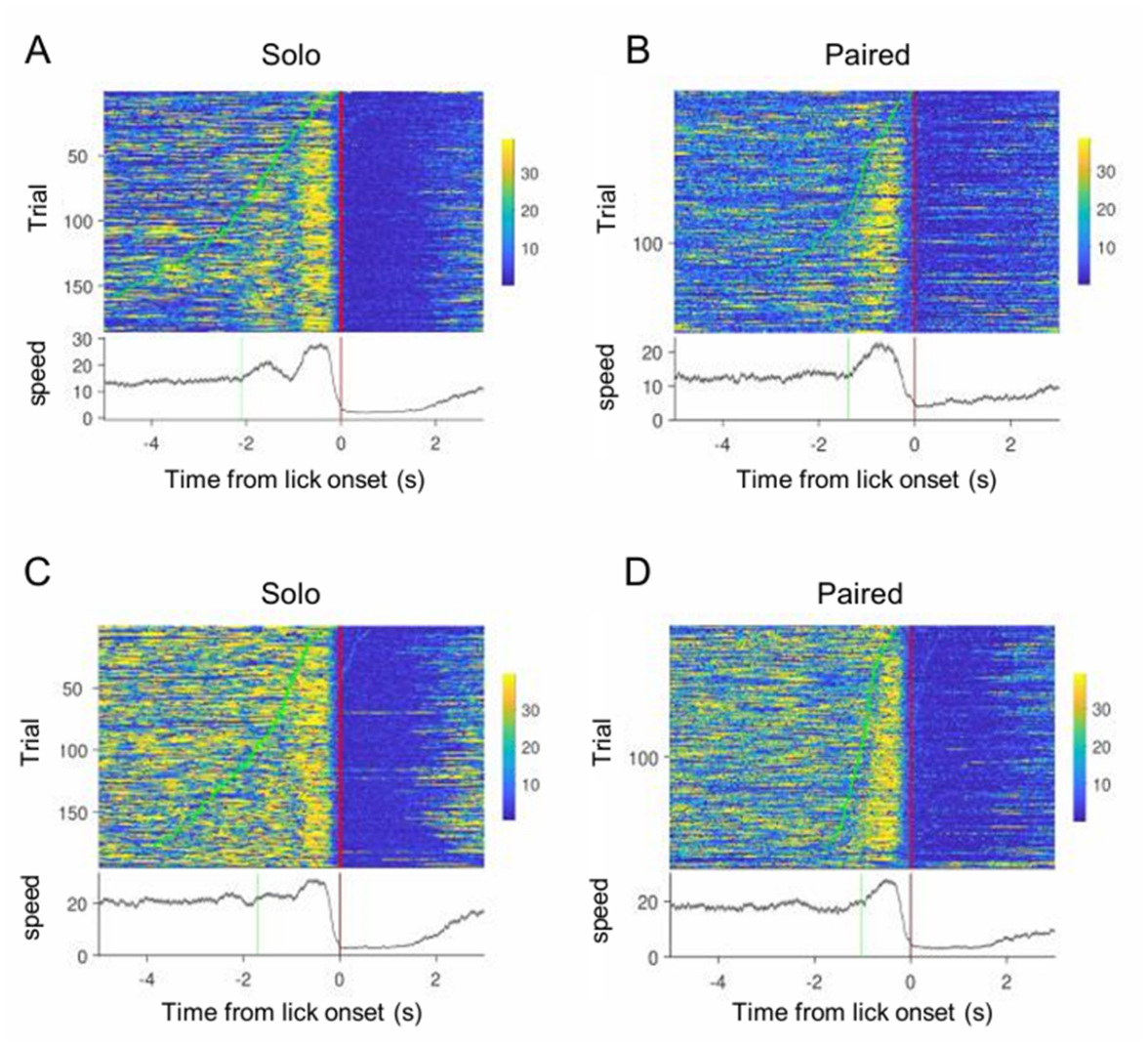
Locomotor speed profiles differ between enhanced and non-enhanced performers across tasks. (A, B) Speed aligned to the first lick during the Solo (A) and Paired (B) tasks for a poor performer. (C, D) Speed aligned to the first lick during the Solo (C) and Paired (D) tasks for a good performer.

**Supplementary Figure 8.**
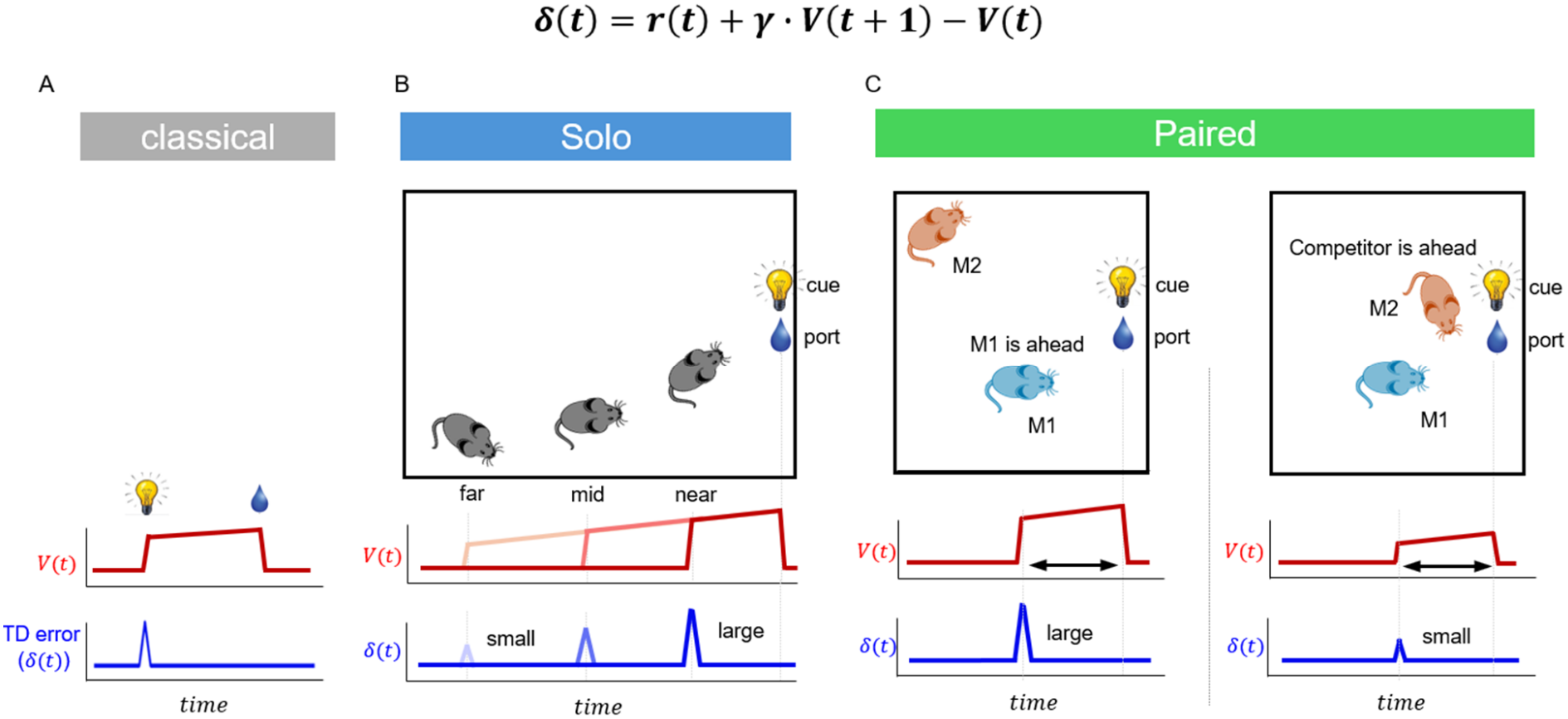
Schematics of value and temporal difference error during the Solo and Paired tasks. (A) Classical conditioning task. A learned cue predicting reward after a fixed delay evokes a constant δ. (B) The Solo task. The farther the animal is from the cue, the more the reward is discounted, yielding a smaller δ. (C) The Paired task. At the same distance, δ is larger when M1 is ahead of the competitor (left) and smaller when the competitor is ahead (right).

## Notes

### Competing Interest Statement

The authors have declared no competing interest.

### Summary of Updates

In this revised version, we corrected typographical and grammatical errors throughout the manuscript. We also revised Supplementary Figure 3 to improve the visibility of the panel labels (C, D, and E). These changes do not affect the results or conclusions of the study.

